# Unbiased simulations capture low-pH opening and sodium permeation in human ASIC1a

**DOI:** 10.64898/2026.12.23.776488

**Authors:** Stephan Kellenberger, Olivier Bignucolo

**Affiliations:** University of Lausanne, Lausanne, Switzerland; Swiss Institute of Bioinformatics, Lausanne, Switzerland; miri dynamics Basel, Switzerland

## Abstract

Acid-sensing ion channels (ASICs) are proton-gated sodium channels, but how acidification drives their opening is unresolved at atomic detail. Here we report, to our knowledge, the first unbiased atomistic simulations in which a closed ASIC opens and conducts Na⁺ upon acidification. We simulated the full-length human ASIC1a trimer in a membrane (ten trajectories, 141 µs analyzed), updating protonation states along each trajectory from Poisson–Boltzmann pKa calculations, and compared this scheme with constant-pH molecular dynamics. Na⁺ conduction occurred in two of six trajectories at pH 5.0–5.5 but in none of four at pH 7.4–8.0. Acidification changed six of eight structural observables, contracting the acidic pocket, opening the Glu79–Glu413 linker clasp, narrowing the central vestibule and widening the wrist; the pore dilated in the conducting trajectories. Na⁺ permeated through a pore gate narrower than in experimental open structures, while the acidic pocket had contracted only partially.

## Introduction

Acid-sensing ion channels are Na⁺-selective channels of the Epithelial Na^+^ channel/degenerin superfamily activated by a drop in extracellular pH ^1–3^. ASIC1a is the most pH-sensitive subtype in the central nervous system, contributing to synaptic plasticity, fear conditioning, and ischemic neurodegeneration, and is a target of considerable pharmacological interest. Extracellular acidification activates ASICs, producing a transient current that ceases as the channels desensitize. Functional ASICs are trimers whose subunits each comprises a large extracellular domain (ECD), two transmembrane helices (TM1 and TM2), and short intracellular termini. Each subunit is organized like a clenched hand, with palm, knuckle, finger, thumb and β-ball sub-domains rising from the two transmembrane helices TM1 and TM2 ^4^ (Figure 1A. The wrist region connects the lower palm to TM1 and TM2 and has been identified as a critical relay in pH-dependent gating ^5–7^. The three subunits enclose a central vestibule and, at each subunit interface, an electronegative cavity formed between the thumb, finger and β-ball of one subunit and the palm of its neighbor: the acidic pocket. The three TM2 helices line the ion pathway; the gate lies in the upper third of TM2, where the closed channel is constricted at the level of Asp434 and Gly437^8^, whereas the Gly-Ala-Ser (GAS) motif further down is thought to contribute to ion selectivity ^1,9,10^. Recent studies showed that a re-entrant loop formed by a stretch of the intracellular N-terminus contributes to the cytoplasmic entry of the channel pore^11^. Structures resolved two Ca²⁺ ions per acidic pocket in the resting state and one in the desensitized state, presumed to stabilize the pairing of the acidic residues ^12^. Comparison of the resting ^13^ and toxin-opened ^14^ structures indicates that activation entails central vestibule contraction, wrist expansion, acidic pocket collapse and pore opening (Figure 1 B-D). More recently, cryo-EM structures of human ASIC1a have been reported in the closed state ^15,16^ and, at various pH conditions, in six major conformations, including an activated state^17^. In this work, the TM helices were shown twisted or untwisted around the pore axis, with TM2 either domain-swapped as in several previous structures ^14–16^, or continuous as in ^8^. The re-entrant loop was only resolved in the two structures with the twisted TM helices ^17^. The open state (termed OL by the authors, PDB 9E4E) was obtained at pH 6.5 in sodium phosphate buffer, which shifts the pH dependence of activation toward alkaline values, most likely by sequestering Ca^2+^. A similar open-like conformation was also observed at pH 7.5 (9E4D). We therefore refer to this structure as the calcium-depleted, pH-opened structure.

**Figure 1.**
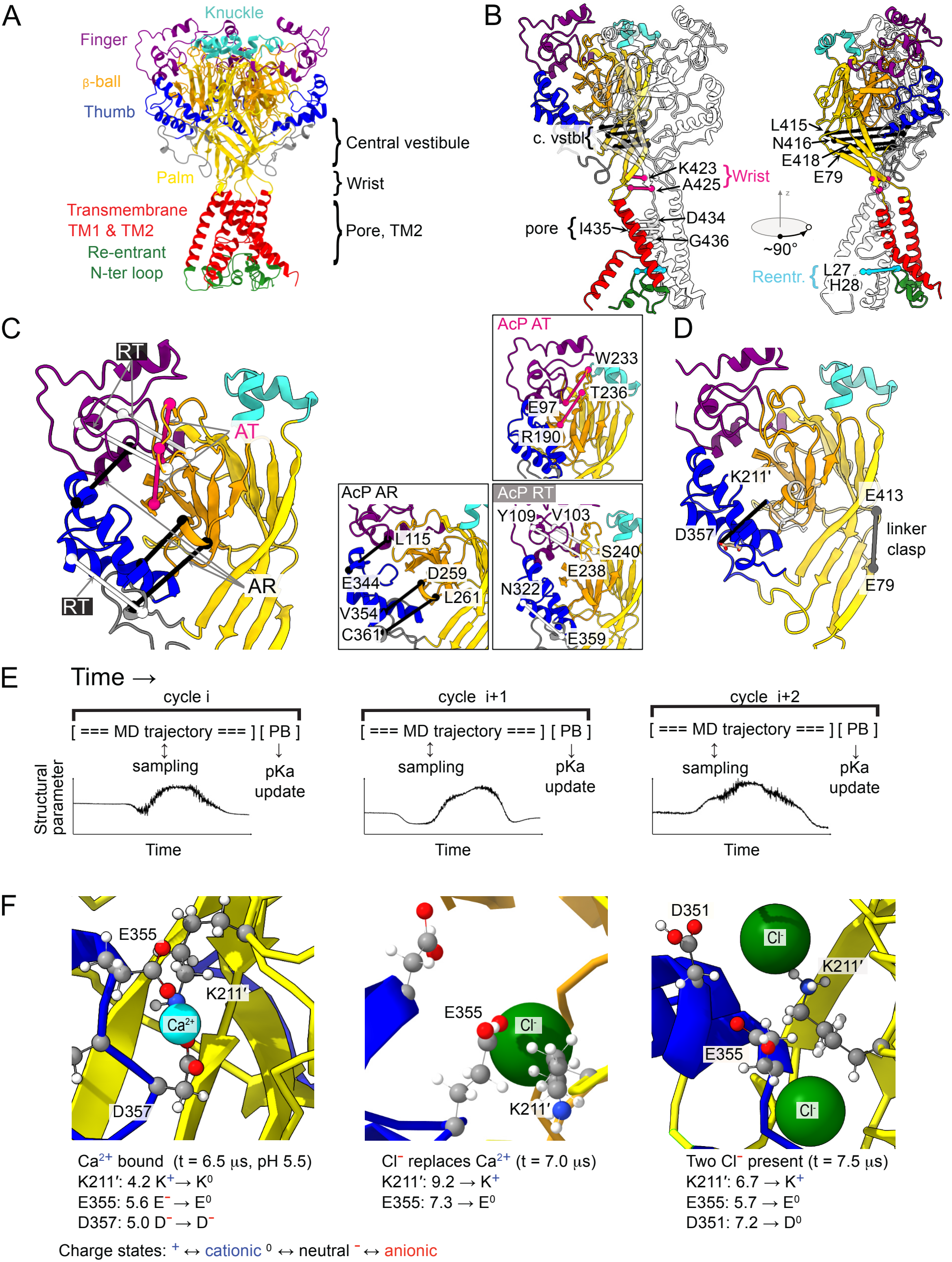
Structural observables and coupled MD-pKa workflow for pH-dependent conformational dynamics with explicit ion contributions. A) Molecular representation of hASIC1a, based on the closed human model h6VTL (PDB 6VTL), colored by domain; brackets indicate the central vestibule, wrist and pore regions. B) Regional observables, each a mean inter-subunit Cα–Cα distance: central vestibule, wrist, pore and re-entrant loop (residues in Table 1); two views rotated by 90°. C) Acidic pocket descriptors along three orthogonal directions: axial-tangential (AcP-AT), radial-tangential (AcP-RT) and axial-radial (AcP-AR); insets show the residues involved (Table 2, Methods). D) Two neighboring subunits (A, B) with the intersubunit observables Asp357–Lys211′ (lower thumb–palm approach; minimum side-chain heavy-atom distance) and the intrasubunit observable Glu79–Glu413 (linker clasp; Cα distance). **E**) Schematic workflow showing sequential cycles of molecular dynamics simulation, conformational sampling, Poisson–Boltzmann pKa calculation, and protonation state updates. **F**) Structural snapshots from the hASIC1a ectodomain illustrating the ion-dependent, many-body electrostatic coupling resolved by the pipeline. The cluster shown (K211′ with E355, D357, D351 and Ca²⁺ or Cl⁻) was chosen for its unusually clear sequence of charge-state transitions. Each snapshot follows a protonation update. Residues are shown as sticks (CPK colors), Ca²⁺ (cyan), Cl⁻ (green) as spheres. Calculated pKa values and resulting protonation states are indicated below each panel (format: residue: pKa → charge state; ⁰= neutral, ⁺ = cationic, ⁻ = anionic). Reference pKa values in aqueous solution: Lys ∼10.5, Glu ∼4.1, Asp ∼3.9. Left (cycle i, 6.5 μs, pH 5.5): Ca²⁺ coordination lowers the K211′ pKa to 4.2, holding K211′ neutral (K⁰). Center (cycle i+1, 7.0 μs): Cl⁻ replaces Ca²⁺, the K211′ pKa rebounds to 9.2 and K211′ becomes cationic (K⁺). Right (cycle i+2, 7.5 μs, two Cl⁻): D351 joins the coupled network (pKa 7.2, D⁰), while K211′ remains cationic at a pKa of 6.7. The three panels together demonstrate that structurally resolved ions shift individual pKa values by several units and couple the charge states of spatially distinct residues in a cooperative, many-body response that is not recovered by methods treating sites independently or omitting explicit ions.

**Table 1.** Overview of the simulations.

| Code | Type<sup>1</sup> | pH method | Applied | Membrane composition<sup>2</sup> |  | Length (ns) & cond. sim.<sup>3</sup> | System size # atoms | Cond strct |
|  |  |  | pH | Extr. leaflet | Intr. leaflet |  |  |  |
|---|---|---|---|---|---|---|---|---|
| dbl210101_abc | dbl | ctrlpHMD | 5.0 | 250 POPC | 246 POPC | 16100 | 750000 |  |
| dbl210101_def | dbl | ctrlpHMD | 5.0 | 250 POPC | 246 POPC | 16100 |  |  |
| dbl_2_5.5_abc | dbl | ctrlpHMD | 5.5 | 302 POPC | 290 POPC | 15600 | 686000 |  |
| dbl_2_5.5_def | dbl | ctrlpHMD | 5.5 | 302 POPC | 290 POPC | 15600 |  | cond B (10.98 µs) |
| dbl_2_7.4_abc | dbl | ctrlpHMD | 7.4 | 303 POPC | 289 POPC | 13200 | 686000 |  |
| dbl_2_7.4_def | dbl | ctrlpHMD | 7.4 | 302 POPC | 290 POPC | 13200 |  |  |
| Traj_5.0.1 | spl | ctrlpHMD | 5.0 | Comp_1 | Comp_1 | 19100 | 409000 | cond A (12.97 µs) |
| Traj_8.0.1 | spl | ctrlpHMD | 8.0 | Comp_1 | Comp_1 | 13100 | 409000 |  |
| Traj_5.0.5 | spl | ctrlpHMD | 5.0 | Comp_2 | Comp_2 | 17600 | 483000 |  |
| Traj_8.0.5 | spl | ctrlpHMD | 8.0 | Comp_2 | Comp_2 | 6600 | 483000 |  |
| namd1 | spl | cpHMD | 5.5 | Comp 1 | Comp 1 | 2200 | 409000 |  |
| namd1 | spl | cpHMD | 8.0 | Comp 1 | Comp 1 | 2200 | 409000 |  |
| namd2 | spl | cpHMD | 5.5 | Comp 1 | Comp 1 | 1940 | 409000 |  |
| namd2 | spl | cpHMD | 8.0 | Comp 1 | Comp 1 | 1920 | 409000 |  |
| Total, ten ctrlpHMD channel trajectories |  |  |  |  |  | 146200 |  |  |

<sup>1</sup>: The type describes whether a double bilayer system, containing two membranes and two channels as done before <sup>48</sup>, named ‘dbl’, was constructed, or a one membrane + one channel system, named ‘spl’.
<sup>2</sup> The complex compositions were as follows
Comp\_1, extracellular leaflet:
121 Cholesterol (CHL) + 120 1-palmitoyl-2-oleoyl-*sn*-glycero-3-phosphocholine (POPC) + 100 1-stearoyl-2-oleoyl-*sn*-glycero-3-phosphoethanolamine (SOPE) + 10 1-palmitoyl-2-oleoyl-*sn*-glycero-3-phosphoinositol (POPI) + 5 1-palmitoyl-2-oleoyl-*sn*-glycero-3-phosphoserine (POPS) + 5 N-stearoyl-sphingomyelin (SSM)+ 2 1-stearoyl-2-oleoyl-*sn*-glycero-3-phosphoglycerol (SOPG)
Comp\_1, intracellular leaflet: 149 CHL1+ 78 POPC + 75 SOPE+ 17 POPI+ 20 POPS + 11 SSM + 10 SOPG
Comp\_2 extracellular leaflet: 143 CHL1+ 144 POPC+ 130 SOPE + 11 POPI+ 6 POPS+ 5 SSM+ 2 SOPG Comp\_2, intracellular leaflet: 178 CHL1+ 95 POPC + 93 SOPE+ 19 POPI+ 25 POPS + 12 SSM + 14 SOPG
Note that the membrane of comp\_2 is essentially the same comp\_1, except for the size: it is 21% larger.
<sup>3</sup> The trajectories with Na<sup>+</sup> permeations are indicated in the last column. All simulations in this table started from h6VTL; the two pH-aware TMD simulations, not listed, started from h5WKU.

**Table 2.** Reference distances (Å) in the resting (5WKU and 6VTL) and toxin-opened (4NTW) structures for the observables of Figures 3, 5 and 6. Δ: 4NTW - 6VTL.

| **Panel** | **Observable** | **Residues** | **5WKU (Å)** | **6VTL (Å)** | **4NTW (Å)** | **Δ (Å)** |
|---|---|---|---|---|---|---|
| A | Asp357–Lys211′ (minimum Asp carboxylate O – Lys Nζ distance) | 357–211′ | 14.69 | 15.12 | 4.48 | −10.64 |
| B | Glu79–Glu413 (Cα–Cα) | 79–413 | 13.68 | 13.12 | 14.11 | +0.99 |
| C | AcP-AT | 190–236; 97–233 | 17.22 | 17.27 | 13.83 | −3.44 |
| D | AcP-RT | 109–238; 103–240; 322–359 | 18.11 | 18.08 | 16.38 | −1.70 |
| E | AcP-AR | 115–344; 259–354; 261–361 | 15.96 | 16.69 | 13.28 | −3.41 |
| F | Central vestibule | 79, 415, 416, 418 | 20.17, 31.24, 27.16, 17.51 (mean 24.02) | 20.22, 31.50, 27.18, 17.25 (mean 24.04) | 16.23, 27.05, 22.83, 14.13 (mean 20.06) | −3.99, −4.45, −4.35, −3.12 (mean −3.98) |
| G | Wrist | 423, 425 | 13.19, 9.12 (mean 11.16) | 12.97, 8.97 (mean 10.97) | 18.29, 16.48 (mean 17.38) | +5.32, +7.51 (mean +6.41) |
| H | Re-entrant loop | 27, 28 | not resolved in 5WKU | 12.14, 12.64 (mean 12.39) | not resolved in 4NTW | — |
| I | Pore | 434, 435, 436 | 6.40, 11.46, 7.82 (mean 8.56) | 6.90, 11.72, 7.87 (mean 8.83) | 12.66, 17.09, 13.98 (mean 14.58) | +5.76, +5.37, +6.11 (mean +5.75) |

Panels refer to Figure 3. Panels A–E: composite over the three subunits, per subunit in the analysis. Panels F, G, I: mean inter-subunit Cα–Cα distance over the three subunit pairs (AB, BC, CA), per residue and averaged over the residues of the region.

Proton sensing is spatially distributed: titratable residues in the acidic pocket, the palm and the wrist shifted the pH dependence when mutated ^6,7,18–21^. The steep pH dependence of activation is consistent with several protonation sites acting cooperatively ^1,22^. The acidic pocket was initially proposed as the proton-binding site whose collapse would trigger opening ^4^, but neutralizing most of its titratable residues produced only modest acidic shifts of pH₅₀ ^19,21^, establishing that it is not an obligatory single trigger. Ensemble Poisson–Boltzmann pKa calculations across the three functional states of hASIC1a combined with functional testing identified proton sensors distributed across the wrist (H73), the acidic pocket (K211, E242) and the palm (E375, E413, E418) ^6^.

The NH₂-terminal re-entrant loop enters the pore from the cytoplasmic side and lines its lower part ^11^; Mutations of some of its residues strongly affect ion selectivity and the pH dependence of activation ^23–25^. The loop has been resolved only in closed and desensitized structures ^11^, and the sole description of its open-state conformation was obtained by inserting the loop of a closed or desensitized structure into the toxin-opened structure ^9^, a construction in which the open-state conformation of the loop is assumed. Whether, and how, the re-entrant loop rearranges upon activation is therefore unknown.

Despite this structural and mutational foundation, the dynamic sequence connecting proton binding to pore opening has not been observed directly, and ASIC structure–function relationships remain comparatively underexplored by molecular dynamics relative to other ligand-gated channels ^26^. Simulations with fixed protonation states were applied to identify cation and proton interaction sites on chicken ASIC1 ^27–29^ or lipid binding regions in ASIC1a and ASIC3^30^. Free-energy simulations combined with unnatural-amino-acid mutagenesis have addressed the basis of Na⁺ over K⁺ selectivity at the lower pore ^10^. Where ion-channel transitions have been approached, the used methods either imposed a reaction coordinate, which pre-orders the events, or fixed protonation states ^6^, the latter precluding the observation of protonation-coupled conformational changes. Constant-pH MD methods allow protonation states to fluctuate by construction ^31–34^; however, the system size, the number of proton sensor candidates and the required simulation length have prevented application to a full-length trimeric ASIC in an explicit membrane.

Here we use controlled pH MD, a pipeline in which residue-specific protonation states are updated at defined intervals using Poisson–Boltzmann electrostatics ^6,35,36^. Of six entirely unbiased simulations conducted at low pH, all starting from the resting state, two reached a conducting state over ∼11–13 µs, with spontaneous Na⁺ permeation providing a functional endpoint that is independent of any crystallographic or cryo-EM reference. We further used pH-aware TMD, a targeted MD approach that updates the protonation states along the RMSD decrease route (Methods). We finally ran four ∼2 µs constant pH MD simulations using the Roux algorithm, thereafter called cpHMD ^33^. A few activation-related conformational changes detected by the controlled pH MD approach, such as the early acidic pocket collapse along the axial-tangential plane were also observed using this more precise but more computationally demanding method.

## Results

### The controlled pH MD pipeline couples ensemble Poisson–Boltzmann electrostatics to conformational sampling

The central methodological element of this study is the controlled pH MD that updates residue-specific protonation states along a single, otherwise unbiased trajectory (Figure 1E). The pipeline alternates between two activities. In the first, a segment of conventional fixed-charge MD is propagated so that the channel samples conformational space at its current protonation assignment ("sampling" phase). In the second, the titratable residues are re-evaluated: conformations drawn from the preceding segment are passed to the linearized Poisson–Boltzmann (PB) solver of the PBEQ module of CHARMM ^35^, the protonation free energy of each titratable site is estimated in its instantaneous structural and electrostatic environment, and the resulting pKa values are compared with the target pH to reassign protonation states ("pKa update" phase), before the trajectory, initiated by a short minimization and equilibration, is continued. The simulation is never restarted from a reference structure, and no convergence of either the conformation or the protonation pattern is sought or expected.

Ions within 3 Å (Na⁺, Cl⁻) or 6 Å (Ca²⁺) of the protein are retained explicitly in the PB calculation, so that the pKa shifts driving protonation changes arise from the full many-body electrostatic network of the site. **Figure 1F** illustrates this across three consecutive update cycles: a lysine residue (K211′) is held neutral while a Ca²⁺ ion coordinates the surrounding carboxylates; as Cl⁻ ions replace it, the electrostatic balance reverses, K211′ becomes cationic, and the protonation states of adjacent acidic residues shift in concert. This example was chosen because the complete sign-and-valence reversal of the coordinating ion makes the cooperative, many-body character of the coupling maximally unambiguous. No claim is made here about the roles of these specific residues as pH sensors. Full parameters are given in Methods.

### Protonation of titratable residues along the simulations

In controlled pH MD, protonation of all titratable residues is adjusted at once at defined intervals (see Methods), whereas in cpHMD it is adjusted one residue at a time. The fraction of protonation f(prot) (1, protonated; 0, deprotonated) was determined for each residue in 100 ns steps and averaged over the three subunits and over all trajectories of a condition (n = 6 and 4 for controlled pH MD at low and high pH, n = 2 for cpHMD). To compare the protonation patterns, we followed f(prot) of individual residues over the first 1800 ns, a period covered by all cpHMD simulations. The time courses of selected Asp, Glu and His residues at low pH were similar for many residues (**Figure 2A** and **Figure S1A**), with f(prot) slightly higher in controlled pH MD at many positions; His73, for example, had a much lower f(prot) in cpHMD.

**Figure 2.**
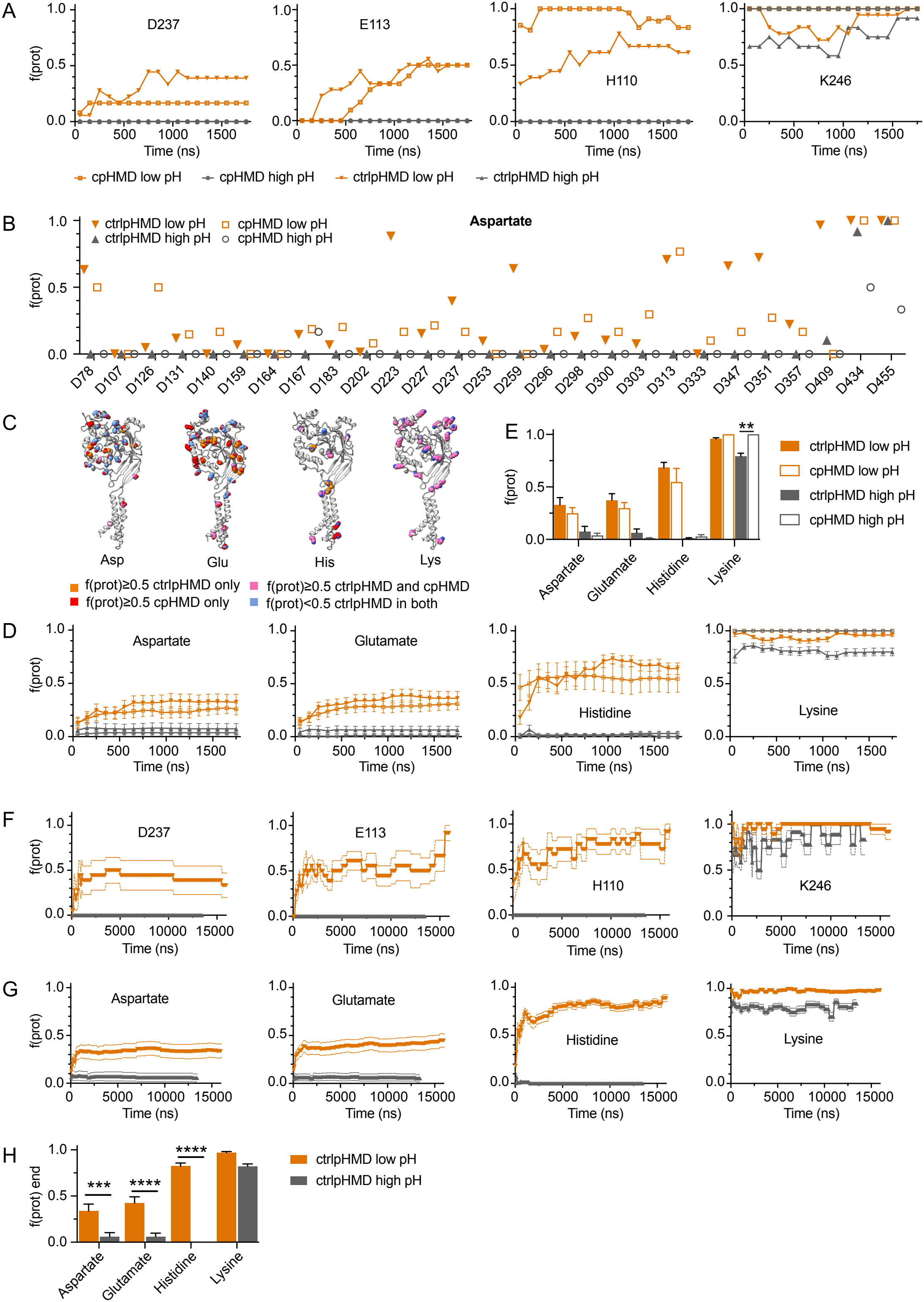
Dynamic protonation changes along the channel opening. **A)** Time course of the fraction of protonation (f(prot)) determined during the first 1800 ns of controlled pH MD and cpHMD simulation at low and high pH conditions for selected residues. Data are averaged over the three equivalent residues per channel and over n = 6 (low pH) and n = 4 (high pH) controlled pH MD and n = 2 cpHMD simulations; in A, no measure of variability is shown. **B)** F(prot) is plotted for each titratable Asp residue for the two simulation types and two pH conditions, of the period 1000-1800 ns. **C)** Structural image of an ASIC1a subunit, highlighting residues with f(prot)<0.5, thus unprotonated (blue) and f(prot) ≥ 0.5 according to controlled pH MD alone (orange), cpHMD alone (red) or controlled pH MD and cpHMD (pink), determined in the period 1000-1800 ns. **D)** average f(prot) time course grouped according to residue type. **E)** f(prot) averaged over the period of 1000-1800ns indicated for the four conditions (two-way ANOVA with Tukey post-test, n=11-34 per amino acid type ; **,p<0.01). **F)** f(prot) from controlled pH MD simulations at the two pH conditions for the same selected residues as in A. The range of SEM is indicated by dotted lines. **G)** average f(prot) time course of controlled pH MD simulations grouped according to residue type. **H)** average f(prot) determined during 9000-13000 ns (high pH) or 11000-16000 ns (low pH) of controlled pH MD simulations (two-way ANOVA with Šidák post-test, n = residues per amino-acid type; ***, p<0.001; ****, p<0.0001).

The frequency of f(prot) changes between successive 100 ns steps was higher at low than at high pH for Asp, Glu and His and differed between controlled pH MD and cpHMD for these residues only for His and tended to decline over the 1800 ns; Lys alone showed high frequencies at high pH; its frequencies were higher in controlled pH MD (**Figures S1B** and **S1C**). The f(prot) of individual residues, averaged over the 1000-1800 ns interval (**Figure 2B, Figures S1D–F**), differed between the approaches in a fraction of the Asp, Glu and Lys residues; for Asp and Glu, residues predicted to be protonated only by cpHMD were rather located on protein surfaces, those only by controlled pH MD in the interior (**Figure 2C**). Averaged per amino acid type, f(prot) time courses were similar for Asp and Glu (**Figure 2D**), and the 1000-1800ns averages did not differ significantly between controlled pH MD and cpHMD at both pH conditions, except for Lys at high pH, where f(prot) was higher in cpHMD simulations (p = 0.0075, **Figure 2E**; two-way ANOVA and Tukey post-test, n=11-34). Thus, f(prot) adapted more often in controlled pH MD, although the mean values were similar.

Over the full trajectories, f(prot) kept changing in some residues until the end of the simulations (**Figure 2F-G** and **Figure S2A**), most frequently in the initial part (**Figure S2B**), partly because update intervals lengthened beyond 2000 ns (median 1000 ns, **Supplementary Table 3**) and probably because substantial pKa changes were absent. Averaged per residue type, f(prot) differed strongly between low and high pH for Asp, Glu and His, whereas Lys was highly protonated at both pH (**Figures 2G** and **2H**).

### Controlled pH MD yields complete activation at low pH but not at high pH

Starting from the resting conformation of human ASIC1a (modeled from PDB 6VTL) 11, the channel was simulated under activating (pH 5.0, 5.5; n = 6) and non-activating (pH 7.4, 8.0; n = 4) conditions (146 µs in total). Trajectories were analysed up to 16 µs (low pH) and 13 µs (high pH). Two of the six low-pH trajectories reached a conducting state, defined functionally by spontaneous Na⁺ permeation at 10.98 and 12.97 µs. None of the four high-pH controls conducted Na+ or showed pore opening, and the pH-dependent differences described below indicate that the transitions are protonation-driven rather than thermal.

Consistent with this, the Cα RMSD from the starting structure was larger at low than at high pH (last 3 µs of each trajectory: 6.2 ± 0.3 versus 4.6 ± 0.4 Å, mean ± SE, n = 6 versus 4 channels, p = 0.038, Mann–Whitney U test; **Supplementary Fig. 3A**). The RMSF over the full trajectories, which include the rearrangements described below, was also larger (residues 26–453: 2.68 ± 0.16 versus 1.98 ± 0.02 Å, n = 18 versus 12 subunits, p = 3.0 × 10⁻⁴; **Supplementary Fig. 3B, D**). The increase was largest in the NH₂-terminal re-entrant loop (residues 16–36: 4.56 ± 0.37 versus 3.28 ± 0.16 Å, p = 0.019) and in the thumb (3.52 ± 0.40 versus 2.23 ± 0.12 Å, p = 0.0021), about 1.3 Å in each against 0.7 Å for the whole protein, whereas the knuckle was unchanged (2.40 ± 0.16 versus 2.39 ± 0.12 Å, p = 0.51; **Supplementary Fig. 3B–D**).

Nine structural observables were monitored (residues and reference distances in **Table 2**; location of measured distances in the channel structure, **Figure 1A-D**). Four regional observables — central vestibule (residues 79, 415, 416, 418), wrist (423, 425), re-entrant loop (27, 28) and pore gate (434, 435, 436) — are mean inter-subunit Cα–Cα distances with the channel as the replicate (n = 6 low pH, n = 4 high pH; **Figure 1B**). We decided to decompose the conformational changes of the acidic pocket into the three possible directions of this globular region. Precisely, three geometrically orthogonal acidic pocket descriptors — the axial-tangential (AcP-AT, 190–236 and 97–233), radial-tangential (AcP-RT, 109–238, 103–240, 322–359) and axial-radial (AcP-AR, 115–344, 259–354, and 261–361) distances (**Figure 1C**; defined in Methods) — together with the linker clasp (79–413 Cα distance) and the lower thumb–palm approach (357–211′ minimum side-chain heavy-atom distance) (**Figure 1D**) are defined. These conformational changes are resolved per subunit (n = 18 low pH, n = 12 high pH), since the three acidic pockets and the two linker contacts carry independent protonation microstates.

Eight of the nine observables, shown in **Figure 1 B-D**, were subjected to a group test (pore dilation was limited to two trajectories and was thus not statistically tested); six of the eight were significantly different between the two pH ensembles. At the level of individual residue pairs, the Asp357–Lys211′ side-chain distance, which measures an intersubunit palm-thumb distance, contracted from ∼14 Å to ∼11 Å at low pH (p = 0.013; **Figure 3A**, time course in the left and distance reached in the last 3 μs of the trajectory in the center panel). At these distances, the pair does not form an ionic bond, as seen in the toxin- and calcium-depleted, pH-opened structures (see the boxplots) and we describe it as an approach, yet a *bona fide* salt bridge (∼4 Å heavy-atom distance) was observed in one of the low-pH trajectories. The Glu79–Glu413 distance is distinguished by what it connects. Glu413 lies in the β11–β12 linker, the two-residue "molecular clutch" (composed by Leu415 and Asn416) sitting immediately above β12, the extracellular continuation of TM2; Glu79 lies at the end of β1, the extracellular continuation of TM1 (**Figure 1D**). We refer to the coordinate spanning them as the linker clasp. The Glu79–Glu413 linker clasp was the most reproducible response in the set (p = 1.73 ×10^-5^; **Figure 3B**), increasing by ∼1 Å at low pH. Both its speed, with a distance change apparent over the first ∼500 ns, and its reproducibility are consistent with a local response to protonation. Glu79–Glu413 spans a similar range among the six experimental structures and among the MD replicates, with the larger values in the open structures and at low pH, respectively. Glu413 is among the principal pH sensors for activation identified by ensemble pKa calculation and functional validation, and Glu79 has been assigned a contributing role ^6^. Glu413, together with Ala81 adjacent to Glu79, is also among the residues whose local backbone deviation correlated with the activation pH₅₀ across a series of Gly212 mutants ^37^. Because the two carboxylates are too far apart to interact directly (ca 13-14 Å in the three resting states), protonation at these positions can act only through their respective local networks, and the opening of the clasp therefore reflects a reorganization of those networks.

**Figure 3.**
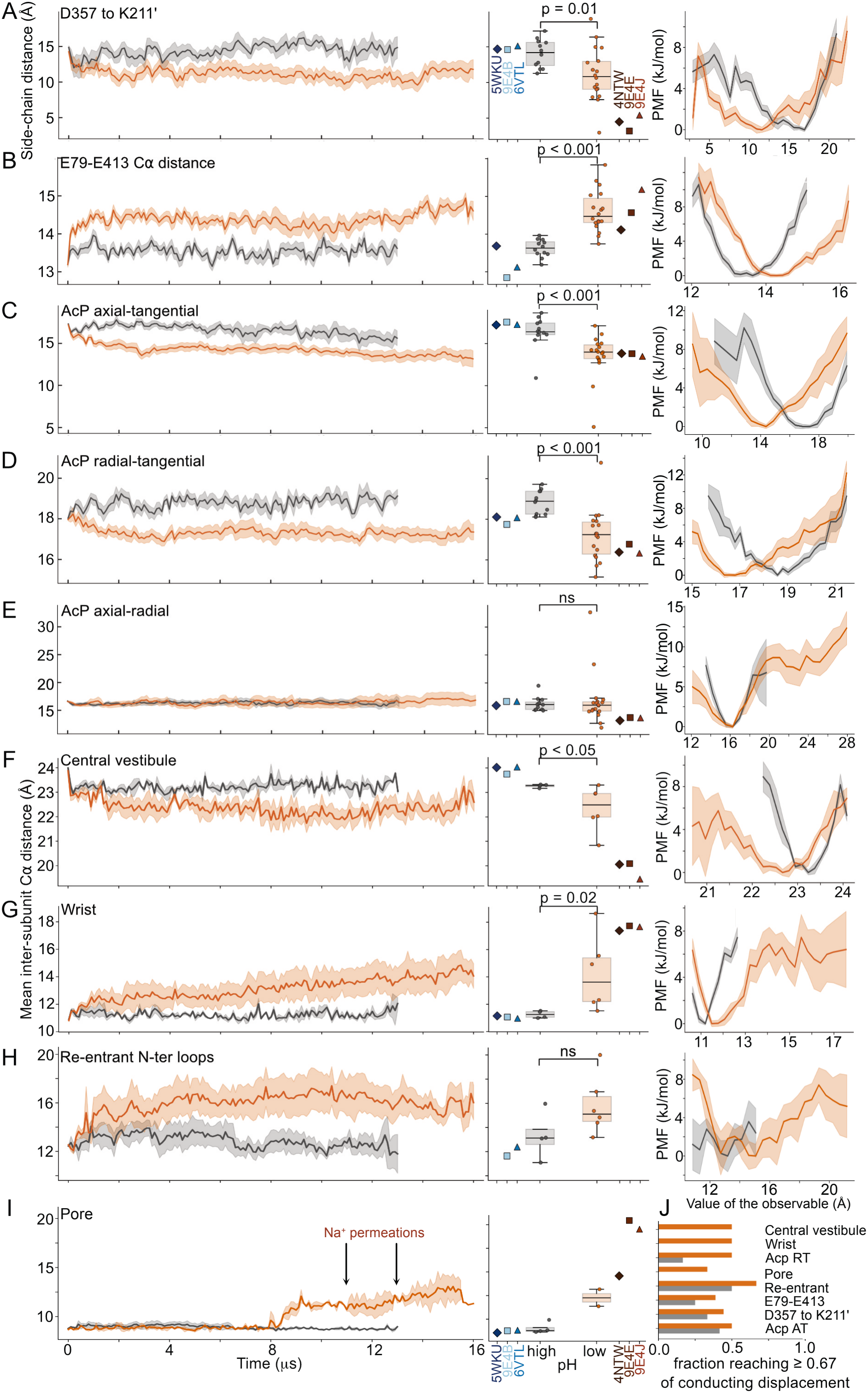
Structural and functional characterization of hASIC1a activation in unbiased controlled pH MD simulations. **A–H)** For each observable, from left to right: the raw distance time series (mean ± SE across replicates; orange, low pH; grey, high pH); the reached state of each replicate, i.e. the mean over the last 3 µs of the simulation (box, median and interquartile range; points, individual replicates; two-sided Mann–Whitney U test, ns, not significant); and the potential of mean force of the pooled ensemble as a function of the observable value (mean ± SD over 300 bootstrap resamplings; bins visited by fewer than two trajectories are not shown). Symbols next to the boxes mark the experimental structures: resting or non-conducting (blue; h5WKU, diamond; h9E4B, square: h6VTL, triangle) and open (brown; h4NTW, diamond; h9E4E, square; h9E4J, triangle) **A)** Asp357–Lys211′ minimum side-chain heavy-atom distance; **B)** Glu79–Glu413 **C)** AcP-AT; **D)** AcP-RT; **E)** AcP-AR; these five observables were resolved per subunit (n = 18 low pH, 12 high pH). **F)** Central vestibule, **G)** wrist and **H)** re-entrant N-terminal loops: mean inter-subunit Cα distances, one value per channel (n = 6 low pH, 4 high pH). **I)** Pore (gate): time series (left) and reached state (center), without PMF; arrows indicate the spontaneous Na⁺ permeation events at 10.98 and 12.97 µs. **J)** Success ladder: fraction of replicates reaching at least 0.67 of the conducting displacement, i.e. of the displacement present at the moment of permeation in the two conducting trajectories (orange, low pH; grey, high pH). Observables are ordered by the difference between the low-pH and high-pH fractions (largest at the top). The replicate unit is the channel for the regional observables and the subunit for the others. AcP-AR is not shown (ns).

This is the class of local, many-body electrostatic response that the explicit treatment of nearby ions in the Poisson–Boltzmann calculations was designed to capture (**Figure 1F**). Among the acidic pocket descriptors, AcP-AT and AcP-RT both contracted at low pH with very high significance (p = 0.000655 and p = 0.000107, respectively; **Figure 3C, D**), both reaching the experimental values. In contrast, the AcP-AR descriptor remained very close to the initial value under both pH conditions (ns; **Figure 3E**). At the first Na⁺ permeation event, AcP-AT and AcP-RT had contracted by 1.3 and 0.9 Å relative to their pre-activation baselines, i.e. by about 38% and 51% of the differences between the resting and toxin-opened structures (3.4 and 1.7 Å; **Table 2).** The acidic pocket therefore responds robustly to acidification, but its full rearrangement as recorded in the toxin-opened structure is not a prerequisite for conduction. This combination, significant movement without obligatory completion, is addressed further in the Discussion. At the regional level, the central vestibule contracted significantly about midway toward the contraction observed when the protein is exposed to MitTx (4NTW structure) or the calcium-depleted, pH-opened structure (9E4E) (p = 0.038; **Figure 3F**). At the permeation events, the wrist had expanded by 4.1 Å, i.e. by about 63% of the difference between the resting and toxin-opened structures (6.4Å; table 2). It further expanded continuously without plateauing after 16 μs, suggesting that longer trajectories could capture a further expansion (p = 0.019; **Figure 3G**). Note that one replicate already expanded slightly more than the experimental structures. The re-entrant loops tended to expand but did not reach significance (ns; **Figure 3H**). Pore dilation was observed in the two conducting trajectories (**Figure 3I**). Interestingly, a distance as small as about 10-11 Å between the investigated Cα atoms (residues 434, 435 and 436) sufficed for permeation, whereas the available experimental structures harbor corresponding values of 14.5-20 Å (see also the HOLE analysis in Figure 4, below).

**Figure 4.**
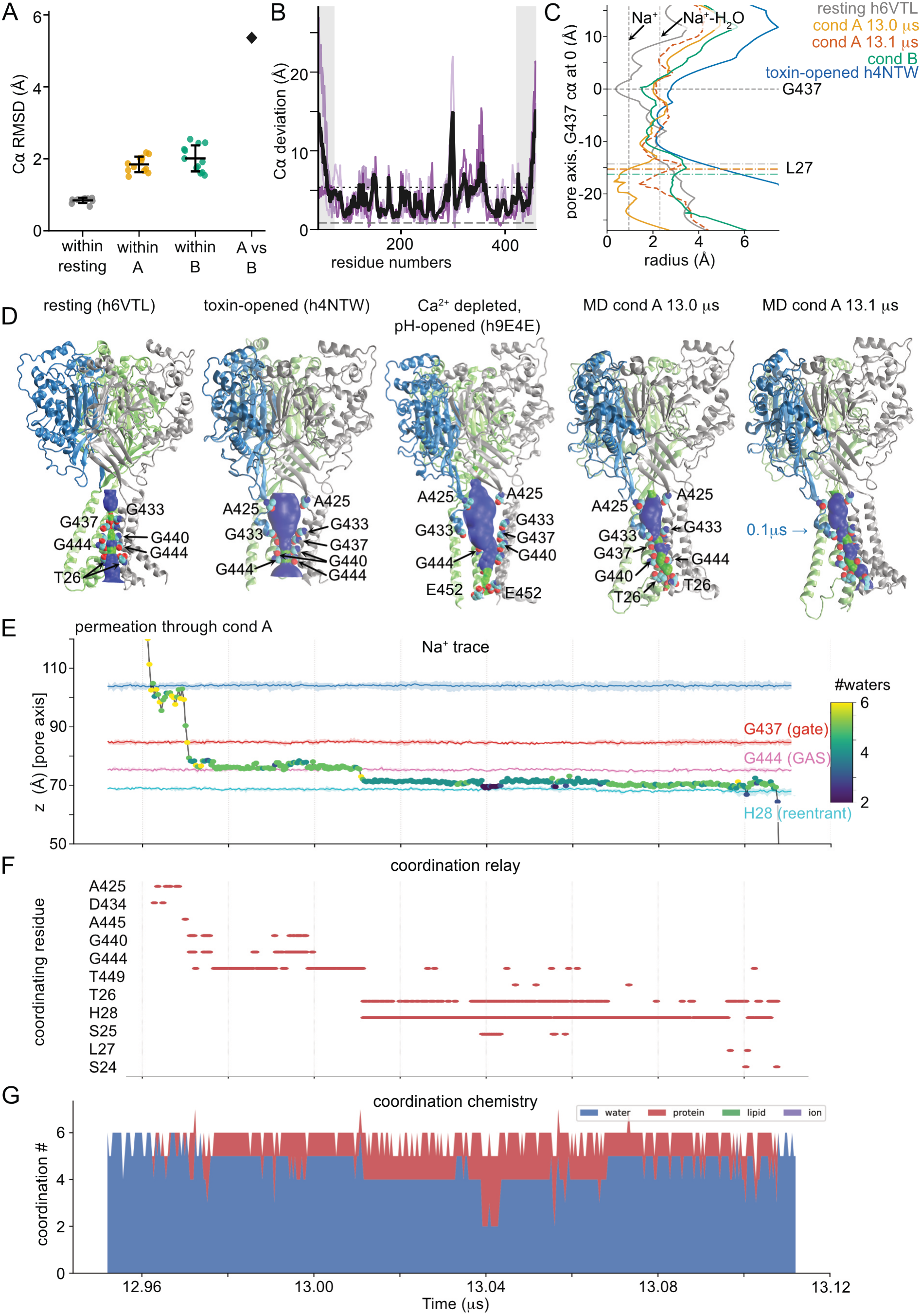
The proton-activated conducting structures harbor a hydrated-sodium-permeable pore. **A)** Within-basin Cα RMSD around each conducting structure (cond A, orange; cond B, green): individual frames (points) and mean ± s.d. (bars), measured to the conducting structure itself over n = 11 frames ±0.5 µs of permeation, shown together with the Cα RMSD within the resting ensemble (grey; baseline: pairwise RMSD between the initial coordinates of five independently set up closed channels, 10 pairs, mean ± s.d.) and the 5.4 cond A cond B separation (diamond). **B)** Per-residue Cα deviation between cond A and cond B, showing one trace per subunit pair (purple) and the mean over the three pairs (black); transmembrane segments shaded **C)** Pore-radius profiles of: resting (h6VTL), toxin-opened (h4NTW), cond A, at 13.0 and 13.1 µs, and cond B structures, computed with HOLE and plotted against the height along the pore axis. The vertical guides mark the radii of bare Na⁺ (∼0.95 Å) and first-shell hydrated Na⁺ (∼2.3 Å) and the horizontal guides mark the gate (G437) and the re-entrant reference (H28). **D)** Pore surfaces of h6VTL, h4NTW, h9E4E, and cond A at 13.0 and 13.1 μs, with pore-lining residues shown as spheres: A425, G433, G437, G440 and the GAS-belt G444 along TM2, E452 (9E4E) and, where available, the pre-TM1 residue T26 at the lower permeation pathway. **E**) Axial position (z) of the permeating Na⁺ in cond A versus time, colored by the number of first-shell water molecules. Horizontal bands give the z-levels (mean ± subunit spread) of the wrist (Y71), gate (G437), GAS belt (G444) and reentrant (His28) rings. **F)** Protein residues within 3.2 Å of the Na⁺ at each frame, showing the hand-off from GAS-belt to reentrant-loop residues as the ion descends. **G)** First-shell coordination of the Na⁺ versus time, partitioned into water, protein, lipid and ion contributions.

A potential of mean force (PMF), calculated as W(x) = −*RTln P*(*x*) + *C*, where P(x) is the normalized occupancy of an observable x, describes the apparent free-energy landscape inferred from the values sampled during the simulations. The minima indicate the most probable values of the observable (x-axis), the width of a well shows the range of values visited within the available simulation time, and the height of W above the minimum (kJ/mol) gives the corresponding apparent free-energy cost. In our analyses, each PMF is referenced to its own minimum, so W is comparable within a pH condition; therefore, our comparison between pH rests on the position and shape of the wells. For the regional observables (central vestibule, wrist and re-entrant loops), most channels changed once (for example, the wrist opened and remained open) instead of crossing repeatedly between small and large values within the simulated time, so that W here is an occupancy profile. All six observables that separated the pH ensembles (boxplots) also harbored a clear displacement of the low-pH minimum relative to the high-pH minimum: Asp357–Lys211′, from 16.9 to 11.6 Å; Glu79–Glu413 from 13.6 to 14.3 Å; AcP-AT from 16.9 to 14.4 Å; AcP-RT from 18.6 to 16.8 Å; central vestibule, from 23.2 to 22.7 Å; and wrist, from 11.2 to 11.5 Å (**Figure 3A-H**, right column). The wells (W ≤ 1 kJ/mol) were separated for AcP-AT and AcP-RT, but they were adjacent for Asp357–Lys211′, where the low-pH well is broad (9–13 Å, against 13–18 Å at high pH) with a poorly defined minimum, for Glu79–Glu413 (narrow wells, offset by less than 1 Å) and for the wrist (minima one bin apart). They partly overlapped for the central vestibule, where the narrow high-pH well lies at the upper edge of the broader low-pH well. When we analyze the PMFs, we note that, for the acidic pocket, the low-pH minima lie at 84% (AcP-AT) and 75% (AcP-RT) of the way from the resting to the toxin-opened value, i.e. within 0.5 and 0.4 Å of the latter, whereas the conducting channels had covered only 38% (AcP-AT) and 51% (AcP-RT) of this distance at permeation time. This means that the ensemble of acidic pocket simulated at low pH contracts further than the conducting channels had at the time of permeation. Or, mechanistically, it suggests that the full collapse of acidic pocket is not necessary for initiating Na^+^ conduction. Regarding the central vestibule and the wrist, the pH conditions differ largely in the range visited. Whereas the central vestibule does not visit lower distances than 22.2 Å and the wrist no larger distances than 12.6 Å in the high-pH trajectories, the low-pH central vestibule visits values as low as 20.7 Å, i.e. almost as low as the experimentally contracted one, and the low-pH wrist, with values around 17.5 Å, extends even more than the experimental structures (∼ 17 Å).

In addition to the comparison with the experimental structures as shown above, progress toward activation was quantified against the open state of the simulations themselves, comparing like with like: reference and test conformations share the same sequence, force field, membrane and protonation protocol. Experimental open structures, by contrast, differ from one another in TM2 arrangement ^8,14,17^, and, as shown in **Figure 4** (below) also largely in respect to the pore cavity. On the other hand, functional evidence points to more than one low pH-induced open state, which may differ from the toxin-opened conformation in TM2 arrangement ^1^. In addition, no experimental open-state structure of the re-entrant loop was available at the start of this work, and pre-TM1 remains unresolved in the open structures reported by Cahill et al. ^17^. We define the reference displacement from the conformations adopted at the moment of ion permeation in the two conducting trajectories, each measured relative to that trajectory’s own pre-activation baseline (Methods). Using this approach, we determined the fraction of replicates at high and low pH condition that had reached ≥ 0.67 of this displacement (**Figure 3J**; Methods). The resulting conducting displacements, i.e. the change from the pre-activation baseline (defined as the mean over 0.5-1.0 μs of each trajectory, after initial relaxation) to the permeation frame of the two conducting trajectories were −0.95 Å for Asp357–Lys211′, +0.59 Å for Glu79–Glu413, −1.31 Å for AcP-AT, −0.86 Å for AcP-RT, −1.17 Å for the central vestibule, +4.05 Å for the wrist, +0.80 Å for the re-entrant loops (not significant; no experimental open structure resolves them) and +2.35 Å for the pore. AcP-AR, unchanged by pH (Figure 3E), is not considered. Relative to the difference between the starting structure (6VTL) and the toxin-opened structure (4NTW; Table 2), these correspond to 9% (Asp357–Lys211′), 59% (Glu79–Glu413), 38% (AcP-AT), 51% (AcP-RT), 29% (central vestibule), 63% (wrist) and 41% (pore); the re-entrant loops have no toxin-opened value (**Figure 3B**).

Our approach as illustrated in **Figure 3J** consists in reporting both the low-pH and high-pH fractions, considering the pH-specificity of engagement, i.e. the difference between the two, as the appropriate indicator of pH-response. Ranked by this difference: central vestibule (low pH 3/6 channels, high pH 0/4, Δ = 0.50) and wrist (3/6, 0/4, Δ = 0.50) share the top rank; pore (2/6, 0/4, Δ = 0.33) and AcP-RT (9/18 subunits, 2/12, Δ = 0.33) follow; then re-entrant loops (4/6, 2/4, Δ = 0.17), Glu79–Glu413 (7/18, 3/12, Δ = 0.14), Asp357–Lys211′ (8/18, 4/12, Δ = 0.11), and AcP-AT (9/18, 5/12, Δ = 0.08). The central vestibule, wrist and pore show the cleanest pH-specific signal: not any high-pH replicate engaged on any of these observables. The re-entrant loop, which leads the ranking by raw low-pH fraction (4/6), drops to fifth when ranked by pH-specificity: 2 of 4 high-pH controls also reached the threshold, reflecting the wide conformational mobility of this element at both conditions. The two low-pH responding AcP dimensions (AT and RT) present a particularly informative contrast: both have identical low-pH engagement (9/18), yet their pH-specificity differs (Δ = 0.33 vs 0.08). AcP-AT is reached by 5 of 12 high-pH subunits, indicating that this geometric component of the acidic pocket is accessible through thermal fluctuation alone and should be interpreted with caution; AcP-RT, by contrast, is comparatively clean (2/12 high-pH subunits) and represents the more reliable pH-driven signal of the two.

Permeation occurred in two independent trajectories at 10.98 and 12.97 µs (arrows, **Figure 3I**). At the observed permeation events, the mean inter-subunit Cα distance of the ensemble constituted by Asp434 (8 – 10 Å), Ile435 (13 – 15 Å) and Gly436 (10-11 Å) was thus about 10-11 Å when averaged, compared to ∼14.5 – ≥ 20 Å in the experimentally open structures ^14,17^. The channel is therefore able to conduct at a gate geometry appreciably tighter than the toxin-bound state or the calcium-depleted, pH-opened structure (9E4E). This supplies a structurally defined, function-anchored reference for "open enough" that is independent of any crystallographic endpoint. Previous functional and structural work had shown differences in ion selectivity and pore geometries associated with transient and sustained ASIC currents ^8,38^, pointing to the existence of more than one conducting ASIC structure.

### Proton activation reaches multiple distinct conducting conformations

The two conducting structures, hereafter named cond A and cond B, were obtained from independent controlled pH MD simulations and differ by ∼ 5.4 Å Cα RMSD. This separation exceeds the width of either conducting basin: it is 2.7-fold larger than the within-basin fluctuations sampled over the 1,000 ns surrounding each conductive state (1.84 ± 0.22 Å for cond A and 2.01 ± 0.36 Å for cond B; n = 11 frames each; **Fig. 4A**), and 6-fold larger than the baseline of the measurement (measurement, which we define as the Cα RMSD between the initial coordinates of five independently set up minimized and equilibrated resting systems, 10 pairs (0.84 ± 0.07 Å).The inter-state difference therefore exceeds the fluctuation of either state about its own representative, consistent with two distinct low-energy basins rather than one broad well. This difference is distributed across the sequence (**Fig. 4B**).

Excluding the flexible N- and C-terminal tails (i.e. considering residues 58–450) reduces the RMSD only modestly (to about 4.5 Å); further excluding the single most divergent loop (residues 293–302) leaves 4.11 Å, still 5-fold above the baseline. The deviation is present in both principal domains at comparable magnitude (extracellular domain 4.5 Å; transmembrane segments 4.6 Å) and is symmetric across the three subunits (4.7, 4.2 and 4.4 Å). Within the tail-trimmed range, the 5% and 10% most divergent residues carry only 31% and 44% of the total squared deviation — well below the >60% expected if a single flexible region dominated — and fewer than half of core residues (47%) lie within 3 Å. Both conducting structures are also distant from the toxin-opened structure (cond A–4NTW 4.08 Å; cond B–4NTW 5.17 Å). Recent cryo-EM suggests that hASIC1a samples a diverse array of transmembrane conformations across its functional states ^17^, and our observations are also consistent with the idea that proton and toxin activation are mechanistically distinct ^8,17^. The pore-radius profiles of the two proton-activated states are consistent with the passage of a partially dehydrated Na⁺ ion, or more precisely, the dynamic passage of a Na^+^ ion. (**Fig. 4C, D**). The resting pore (h6VTL) is fully occluded at the level of G437 (radius 0.38 Å), too narrow to admit even a bare Na⁺. Both proton-activated pores are much narrower at this level (∼2.0-2.1 Å for cond A and ∼1.5 Å for cond B) than both the toxin-opened structure (4NTW, ∼2.7 Å) and the calcium-depleted, pH-opened structure (9E4E, ∼5.0 Å), in agreement with the view that the MitTx-opened structure represents a distinct, possibly over-dilated open conformation ^8,14^. The two conducting states differ most at the reentrant loop, which we resolved dynamically for cond A by computing HOLE profiles at two points along the permeation trajectory: while the ion is still held above the reentrant loop (t = 13,000 ns) the lower pore is constricted at the re-entrant loop (level of His28, radius ∼0.4 Å), whereas as the ion traverses it (t = 13,100 ns) the reentrant loop has dilated (radius ∼1.6 Å) to allow a hydrated Na^+^ to pass through (**Fig. 4 C, D**). In other words, the dynamic channel-ion interaction correlates with the relaxation of this area to allow the permeation. Based on previous studies that place the gate at Asp434-Gly437 ^8,13,14,39^, we took Gly437 as the reference level and defined the conductive state as the conformation adopted at the moment a Na⁺ ion traverses G437; however, the permeation trajectories (**Fig 4** and **Supplementary Video**) show that, in cond A, the ion remains coordinated by reentrant-loop residues considerably longer than at the gate. Overall, the pore surface is lined by the canonical TM2/GAS-belt residues together with the reentrant segment, in agreement with structural predictions that the lower pore is formed largely by the reentrant loop ^9,11^.

To our knowledge, these simulations provide the first complete, unbiased permeation event through a proton-activated hASIC1a conducting state, in a simulation initiated from the closed state, that resolves the reentrant loop — a region absent from the toxin-opened structure used in earlier ASIC permeation simulations ^10^, whose omission is a limitation of that work. We tracked single Na⁺ ions through both conducting states, cond A (**Fig. 4 E-G**) and cond B (**Supplementary Fig. 4**). In cond A, the ion shows little interaction with the G437 gate and dwells ∼40 ns at the GAS belt while retaining ∼4–5 coordinating waters; it is then most strongly retained at the reentrant loop, where it is coordinated by up to four protein residues, essentially His28, with intermittent contacts with Ser25 and Thr26, for ∼100 ns before this area opens and it reaches the intracellular vestibule. Throughout the transit. the total first-shell coordination remains near six, with backbone and side-chain oxygens transiently replacing waters at the constrictions (**Fig. 4G**); the deepest partial dehydration coincides with the passage of the ion at the reentrant loop rather than the gate. This water-for-carbonyl exchange is the close-fit permeation mechanism inferred for ASICs from earlier structures and simulations ^10^, here observed directly at the reentrant constriction, and is consistent with the weak (∼10-fold) Na⁺/K⁺ selectivity of ASIC1a, in which the permeant ion is only partially desolvated ^1^. In our simulations, the permeating ion never contacts E452 or D455, supporting the proposal that these residues lie outside the conduction pathway once the reentrant loop is present, ^9^, but in clear contrast with the calcium-depleted, pH-opened structure (9E4E), in which the narrowest constriction is located at the level of the side chains of the three Glu452 residues (∼1.5 Å) (**Figure 4D**). Cond B differs in its permeation dynamics: the ion crosses in under 40 ns and spends more than half of that time at the gate, consistent with its open reentrant loop shifting the principal resistance from the reentrant segment (as observed in cond A) toward the gate. Two Cl⁻ ions also crossed the pore of the cond B channel, 1 and 2 µs after the Na⁺ ion; none crossed in cond A.

These observations are based on two proton-opened structures only; a full description of the conducting ensemble would require enhanced sampling or additional activating trajectories. Nonetheless, the existence of two distinct, structurally separated conducting states, differing in both gate width, dynamics, and reentrant-loop conformation, is consistent with accumulating functional and structural evidence for multiple open states of ASIC1a ^8,17^.

### pH-aware targeted MD toward 4NTW reproduces the local gating rearrangements but reaches neither conducting structure

To test whether the toxin-opening pathway passes through either proton-activated conducting conformation, and also to probe the mechanical accessibility of each gating observable during a defined structural transition, we drove the resting channel (h5WKU) toward h4NTW by an RMSD restraint with protonation states updated at each RMSD interval. We term the approach pH-aware TMD: the drive was interrupted every ∼0.8–1.0 Å of RMSD progress, and the instantaneous conformation, its nearby ions and the membrane width were passed to the CHARMM PBEQ solver to recompute the pKa of every titratable residue; protonation states were updated where required, the system was briefly re-equilibrated, and the next TMD step was taken (Methods; ^6^). Two independent replicates were run; the re-entrant loop was absent from the pore model. All individual distances reported below are free, unrestrained observables, since only the global Cα RMSD is driven; they are plotted as a function of the RMSD to the MitTx-opened structure ^14^.

An unrestrained simulation, like our controlled pH MD, evolves along time, whereas in a TMD, the apparent time does not correspond to the same physical notion. For this reason, we compare the trajectories qualitatively and report the TMD evolution as a function of the RMSD to the target. At the level of individual residue pairs (**Figure 5A, B**), the Asp357–Lys211′ distance contracted toward its 4NTW value in both replicates without reaching it (from about 15 to 11 Å, against 4.5 Å in 4NTW). Such a local response is easily missed when the transition is steered by a single global RMSD to all Cα atoms of the structure. The Glu79–Glu413 linker clasp opened in both replicates (from 13.5, TMD1 and 13.7, TMD2 to 14.3, TMD1 and 14.2 Å, TMD2; 5WKU, 13.7 Å; 4NTW, 14.1 Å), to the same value as in the controlled pH MD simulations. In contrast to the controlled pH MD simulations, in which the clasp opened very early in the trajectory, it opened late in the TMD drive, in the same range of imposed RMSD as the wrist and pore expansion (half-rise at 2.6 and 1.8 Å for the clasp, 2.3 and 2.0 Å for the wrist, and 2.1 and 1.7 Å for the pore, in TMD1 and TMD2, respectively). Given the small difference between the resting and toxin-opened values (0.43 Å) relative to the standard errors (0.1–0.4 Å), this agreement is consistent with the controlled pH MD result. The three AcP descriptors differed in mechanical accessibility (**Figure 5C–E**). AcP-RT (**Figure 5D**) showed the most reliable convergence: both replicates ended within 0.3 Å of the 4NTW value (16.6 and 16.3 Å; 4NTW, 16.4 Å). AcP-AT (**Figure 5C**) showed a replicate split: TMD2 converged from 17.2 to 13.9 Å, reaching the 4NTW value (13.8 Å), whereas TMD1 reached only 15.4 Å, and only in the last steps. AcP-AR (**Figure 5E**) fell from about 16.0 Å (5WKU) to 14.5–14.8 Å, i.e. 44–54% of the way toward 4NTW (13.3 Å), only at imposed RMSD below ∼2.1 Å and despite the augmented restraint force in the final steps. AcP-AR was not significant in the controlled pH MD (ns), showed only a marginal trend in cpHMD (p = 0.065; see below) and was incomplete in TMD; this suggests that full AcP-AR collapse as observed in the toxin-opened structure may require structural determinants specific to the interaction with MitTx rather than the acidification. Among the regional observables, the central vestibule (**Figure 5F**) was already narrower than in 5WKU in the first bin of the drive (22.1–22.2 Å, against 24.0 Å) and contracted further, almost to the value of the toxin-opened state at the end of the drive (4NTW, 20.1 Å), in both replicates. The wrist (**Figure 5G**) and pore (**Figure 5H**) expanded via steep sigmoidal profiles that developed only at RMSD < 2.5 Å (TMD1) and < 2.1 Å (TMD2) and required augmented restraint force to complete; at the end of the drive, TMD2 remained 0.7–0.8 Å short of the 4NTW values. In the pore, (**Figure 5H**), the two replicates ended at ∼ 14.0 and ∼ 14.5 Å (4NTW: 14.6 Å), above the 10-11 Å at which Na^+^ permeated in the controlled pH MD (**Figure 3I**). The late, force-requiring character of this wrist-pore step is consistent with the wrist-TM2 junction constituting an essential mechanical barrier in the activation pathway; we propose that in proton-driven activation, the free energy deposited by protonation of wrist sensors such as H73 ^6,7^ presumably fulfils the role performed here by the increased mechanical force. The idea that local protonation events provide the driving energy to overcome a specific conformational barrier is consistent with the broader paradigm of proton-coupled conformational switching in membrane proteins, where coupling free energy between protonation and conformational change determines gate-opening rates ^40^. More generally, our observation that a mechanically driven transition (TMD) elicits the same gate-region rearrangements as spontaneous protonation-driven activation indicates that these rearrangements are robust signatures of hASIC1a activation. However, although the regional observables converged toward their 4NTW values, neither replicate approached either proton-activated conducting structure closely at any point along the drive (**Figure 5I**): the Cα RMSD to cond A and cond B remained between 3.4 and 5.2 Å throughout. The closest approach, to cond A (3.4 Å at about 30% of the drive), was smaller than the RMSD between 4NTW and cond A (4.08 Å) but still about four times the baseline of the measurement (0.84 Å). In other words, in our hands, the toxin-opened structure (4NTW) does not seem to be an intermediate on the proton-activation pathway, consistent with structural evidence for mechanistically distinct activation modes of ASIC1a ^1,17,41^.

**Figure 5.**
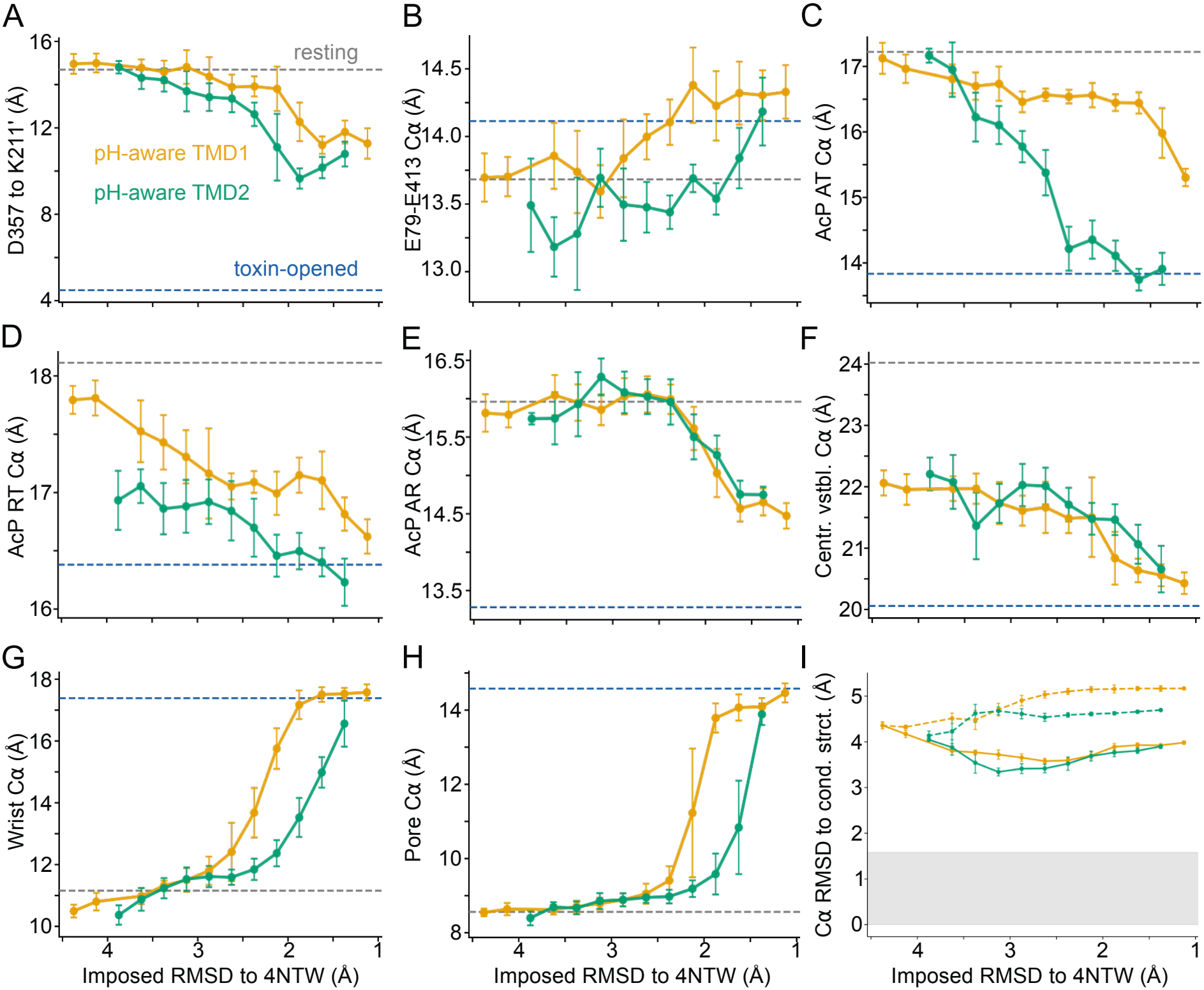
pH-aware targeted MD toward 4NTW reproduces the local gating rearrangements of activation but reaches neither conducting structure. **A–H)** Free (unrestrained) gating observables as a function of the imposed Cα RMSD to the toxin-opened structure (4NTW). The axis is inverted so that the resting state is at left and the open state at right. Mean ± SEM over the three subunits, binned in the imposed-RMSD coordinate (0.25 Å bins); orange, pH-aware TMD1; green, pH-aware TMD2. Grey and blue dashed lines mark the resting (5WKU) and toxin-opened (4NTW) values of the observable. **A)** Asp357–Lys211′ minimum side-chain heavy-atom distance; **B)** Glu79–Glu413 **C)** AcP-AT; **D)** AcP-RT; **E)** AcP-AR; **F)** central vestibule, **G)** wrist and **H)** pore (composite inter-subunit Cα distances). **I)** Cα RMSD between the driven structure and cond A (solid lines) or cond B (dashed lines) as a function of the imposed RMSD to 4NTW (x-axis as in A–H); orange, TMD1; green, TMD2; the grey band marks the baseline of the measurement (0.84 Å).

### Constant-pH MD simulations reproduce the direction of the inter-subunit rearrangements and of the acidic pocket axial-tangential response

We repeated the low- versus high-pH experiment using the constant-pH MD algorithm of the Roux laboratory ^32,33^, cpHMD, which updates titratable side chains dynamically, one at a time, at the imposed pH. Two independent trajectories per pH condition reached ∼1.9-2.2 µs each (**Figure 6**). The analysis window was set to the last 1,000 ns of each trajectory to maximize sampling. The two single-residue observables, Asp357–Lys211′ and Glu79–Glu413, showed no separation between pH conditions (ns for both; **Figure 6A, B**).

**Figure 6.**
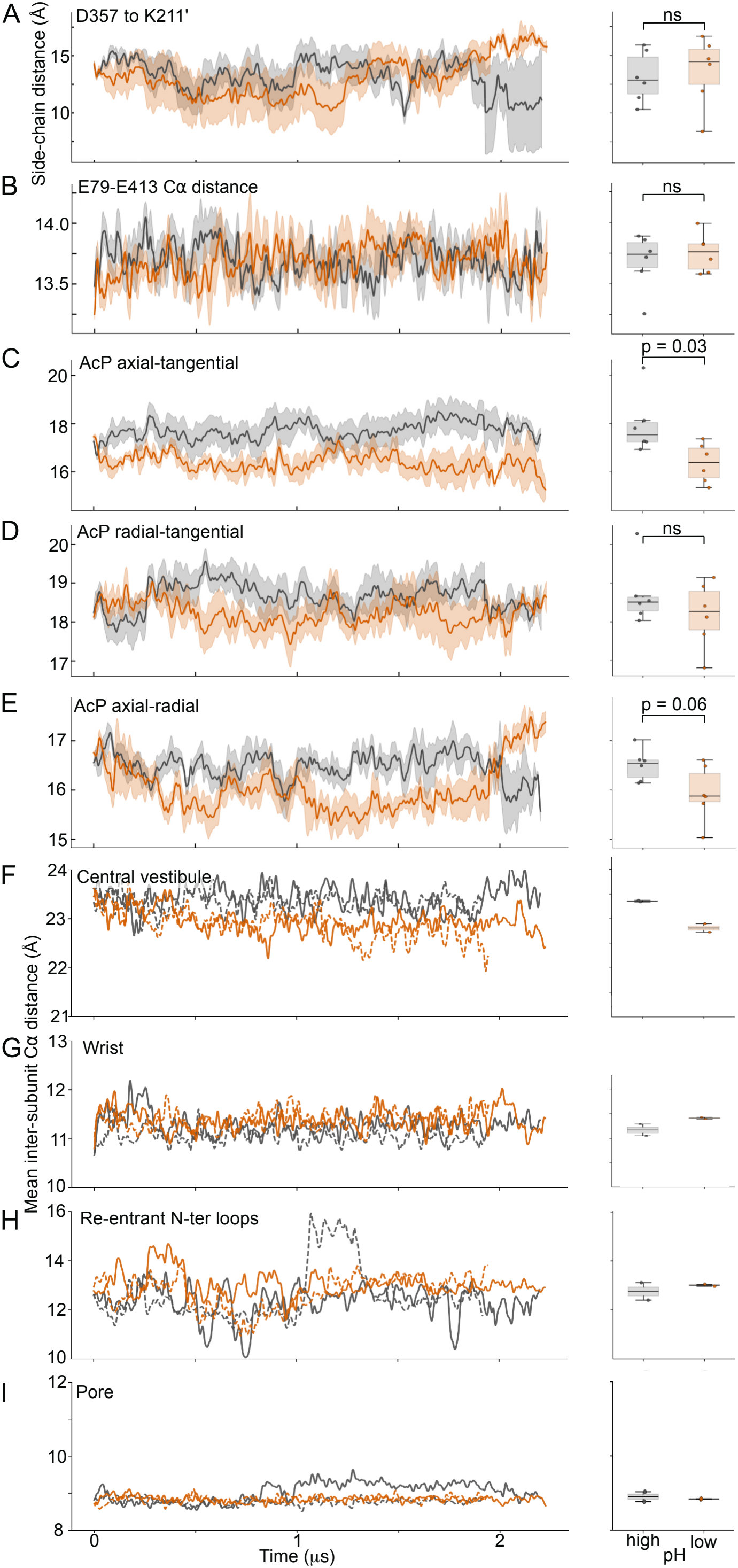
Constant-pH (cpHMD) simulations reproduce the direction of the collective inter-subunit rearrangements and the acidic pocket axial-tangential response. Two independent trajectories of ∼2 µs were run per condition, at high pH (grey) and low pH (orange). In each panel the left plot shows the time course and the right plot the distribution of the per-replicate mean distances over the last 1,000 ns. **A)** Asp357–Lys211′ minimum heavy atom side-chain distance and **B)** Glu79–Glu413 **C)** AcP-AT (p = 0.026), **D)** AcP-RT (ns) and **E)** AcP-AR (p = 0.065). Panels A–E are defined per subunit: traces are the mean ± SE across the three subunit copies of the two trajectories, and tests are two-sided Mann–Whitney U tests with n = 6 per group. **F)** Central vestibule (residues 79/415/416/418), **G)** wrist (423/425), **H)** re-entrant N-terminal loops (27–28) and **I)** pore (434–436): inter-subunit composite distances, each the mean Cα–Cα distance over the three subunit interfaces. The two trajectories per pH are drawn individually (solid and dashed lines) and each box summarizes the two per-trajectory values; no test was applied (n = 2).

However, among the three acidic pocket geometry descriptors, the axial-tangential distance (AcP-AT) contracted significantly at low pH (p = 0.026; **Figure 6C**) and the axial-radial descriptor (AcP-AR) showed a marginal trend in the same direction (p = 0.065; Figure 6E), despite a reversal of the values during the last 200 ns. The radial-tangential descriptor (AcP-RT) was not different between the two pH conditions (**Figure 6D**). The replication of AcP-AT significance across the cpHMD and the controlled pH MD, two methods with fundamentally different update algorithms, driven by independent trajectories, constitutes a cross-validation in this study. Given the number of replicates, we did not perform any statistical test on the regional observables. Their direction was consistent with the controlled pH MD simulations and the pH-aware TMD, but the signals were small except for the central vestibule (means of the two trajectories over the last 1,000 ns, low versus high pH): the vestibule was narrower by 0.5 Å (22.9 versus 23.4 Å; **Figure 6F**), whereas the wrist was wider by only 0.2–0.3 Å (11.4 versus 11.2 Å; **Figure 6G**), and within the range spanned by the high-pH trajectories in the case of the re-entrant loops. The pore was unchanged (8.9 Å; Figure 6I), and no pore opening or Na⁺ permeation occurred in the cpHMD trajectories, consistent with the timescale: pore expansion and permeation occur at >8 µs in the controlled pH MD simulations, well beyond the ∼2 µs reached here.

### Order of events

The convergence of controlled pH MD, pH-aware TMD and cpHMD on the same directional responses allows us to propose an ordering of the structural events accompanying hASIC1a activation. The four sources of structural information are: the time series and statistical tests of controlled pH MD (**Figure 3**), the mechanical accessibility ordering from the TMD free observables (**Figure 5**), the early-time detection of some observables using the cpHMD at ∼2 µs (**Figure 6**), and the structural state of the two proton-activated conducting conformations at permeation time (**Figure 4**). For the controlled pH MD, the timing of each response was quantified as t½, the time at which the mean low-pH time course had reached half of its final separation from the mean high-pH time course, and sustained for at least 1 µs (Methods). This was 0.3 µs for Glu79–Glu413, 0.8 µs for AcP-AT and AcP-RT, 1.3 µs for Asp357–Lys211′, 1.5 µs for the central vestibule, ∼6.2 µs for the wrist and ∼8.5 µs for the pore (Supplementary Table 2; with 95% Cis not defined for AcP-AR,the re-entrant loops, which did not separate the two pH ensembles, and the pore, since n = 2). These values fall into three groups, which we call the early (≤ 1.5 µs), intermediate (∼6 µs) and late (∼8-9 µs) phases.

Early phase (t½ ≤ 1.5 µs): mobilization and contraction of the ECD. In the controlled pH MD, the Glu79–Glu413, AcP-AT and AcP-RT distances reach half of their final separation between the pH groups within 0.8 µs (**Figure 3B-D**). This early response is partly reproduced in the pH-aware TMD, where AcP-RT decreases in both replicates, AcP-AT early in one replicate and only at the end of the path in the other. However, the Glu79–Glu413 distance increases only late and non-monotonically (**Figure 5B–D**). In the cpHMD, only AcP-AT is significantly separated (p = 0.026, **Figure 6C**), while Glu79–Glu413 and AcP-RT are not (**Figure 6B, D**). Glu413 is among the principal pH sensors identified by ensemble pKa calculations and functional validation ^6^, where its protonation is predicted to stabilize the transition; while it does not interact directly with E79, its protonation may disrupt the local network and account for the speed of this response. This clasp opening could be a priming event that unlocks the β1-β12 linker junction, mechanically coupling TM1 to TM2 and preparing the wrist region for the downstream collective rearrangements. The two acidic pocket directions also contain pH-sensing residues: Glu238 (RT), the top-ranked residue of the ensemble pKa analysis, deprotonated in the closed and protonated in the open model, and Glu97 (AT), a sensor of steady-state desensitization ^6^; voltage-clamp fluorometry (VCF) likewise places several acidic pocket movements before or with current onset ^19^. AcP-AT (t½ = 0.8 µs) is contracted by two-thirds of the conducting-channel displacement in 9 of 18 low-pH and also in 5 of 12 high-pH subunits (Δ, the difference between the two fractions, = 0.08; **Figure 3J**), whereas AcP-RT is so in 9 of 18 and 2 of 12 (Δ = 0.33). Contrary to ACP-RT, AcP-AT is thus accessible through thermal fluctuation and is better read as an early indicator of acidic pocket protonation than as a pH-specific step, consistent with its path-dependence in the TMD. Still in the early phase, in the controlled pH MD, also the ECD contracts at low pH: the Asp357–Lys211′ side-chain distance decreases from ∼14 to ∼11 Å (p = 0.013, **Figure 3A**) and the central vestibule contracts (p = 0.038, **Figure 3F**). The vestibule is engaged in 3 of 6 low-pH channels and in none of the 4 high-pH channels (Figure 3J). In the TMD, both contract in both replicates, the vestibule gradually along the path and Asp357–Lys211′ mainly in its second half (**Figure 5A, F**). In the cpHMD, the vestibule tends to contract within the second µs (**Figure 6F**), but Asp357–Lys211′ does not separate (**Figure 6A**). Together with the acidic pocket in two of its three possible orthogonal directions, these contractions indicate that the ECD contracts in an early phase, before the wrist and pore move.

Intermediate phase (t½ ∼6 µs): wrist expansion. This enlargement is significant in controlled pH MD (p = 0.019, **Figure 3G**), harbors the same directional trend in cpHMD, although small (+0.2 Å) (**Figure 6G**), and, interestingly, is marked by a late sigmoidal function in pH-aware TMD (**Figure 5G**). The wrist expands as the lower palm-to-TM domain junctions release, where residues 76 and 420 serve as fulcrum about which upper ECD compression converts to lower ECD widening. We interpret this step as the mechanically costly bottleneck, possibly driven by the protonation of H73 ^6,7^.

Late phase (t½ ∼8-9 µs): pore dilation. The pore dilates and the Na^+^ permeation is observed in 2 of 6 controlled pH MD channels, at 10.98 and 12.97 µs (**Figure 3I**); in the TMD, the pore follows the wrist in both replicates with the same late sigmoidal course (**Figure 5G, H**). At permeation, (10.98 and 12.97 µs), the wrist has expanded by 5.7 and 2.4 Å and the pore by 2.1 and 2.6 Å relative to the pre-activation baseline (Supplementary table 1).

In this study, the decomposition of the acidic pocket collapse into its three orthogonal directions allows us to characterize which of these directions respond more likely or earlier to the acidification. The AcP-AR collapse was not significant in controlled pH MD, showed only a marginal trend in cpHMD (p = 0.065) and went only about halfway toward 4NTW in TMD despite augmented forces; it is therefore the direction of the acidic pocket least accessible to proton-driven activation in our simulations. One possible interpretation is that AcP-AR collapse, as seen in 4NTW ^14^ requires additional stabilization provided by MitTx binding, or is related to full Ca^2+^ depletion in toxin-free hASIC1a ^17^.

The three methods together resolve a mechanistic picture that no single method could provide alone: controlled pH MD gives the full timescale and functional endpoint; cpHMD reproduces the early AcP-AT contraction within 2 µs; pH-aware TMD shows that the wrist and pore respond only late along the imposed path, in line with a slow wrist-pore step. Their agreement on direction, and on the early vestibule and acidic pocket responses preceding the wrist and pore expansion, provides a structurally grounded sequence for complete proton-driven ASIC1a activation. This sequence parallels the one inferred from static cASIC1 structures, which could not resolve timing ^13^. The simulations add it.

## Discussion

Since ASIC opening is initiated by protonation events, most likely spots of initial conformational changes are expected to be located close to protonation sites for activation. Residues that likely act as pH sensors for ASIC activation were proposed in the acid pocket, lower palm and the wrist ^7,18,19,21,26,42^. Our recent comprehensive study identified as confirmed pH sensors of activation Glu242 of the acidic pocket, Lys211, shown here to be involved in an early intersubunit distance change (Lys211-Asp357), Glu375, Glu314 and Glu318 of the palm which are all close to the “linker clasp”, marking another early distance change, and finally His73 of the wrist ^6^. Engineered disulfide bonds between residues of the acidic pocket α5 helix and the palm of the neighboring subunit decreased ASIC currents, highlighting the functional importance of the acidic pocket movement and/or the distance change between the subunits ^13,43^. Photo-crosslinking of residues within the acidic pocket induced an acidic shift of the activation pH dependence and accelerated desensitization and deactivation ^44^. Based on these experiments, the authors concluded that the collapse of the acidic pocket stabilizes the open state rather than inducing channel opening. The acidic pocket was not fully collapsed when the pore conducted: at permeation, AcP-AT (the direction that differs most between the resting and toxin-opened structures; mean of the three subunits) had contracted by 1.3 Å, 39% of that difference (Supplementary Table 1), and two of the four low-pH channels that did not conduct contracted it more (2.7 and about 4 Å versus 1.2 Å in both conducting channels; last 3 µs). This early movement (t½ 0.8 µs) is thus neither complete at opening nor predictive of it, in line with the conclusion of Rook et al. ^44^ that the collapse stabilizes the open state rather than inducing opening. The simulations extend at most 4.5 µs beyond permeation and cannot test the stabilization itself.

In the experimental context, ASIC opening is extremely rapid and followed by desensitization, which is about 100 times slower. With fluorescence approaches such as VCF, it is possible to obtain kinetic information of conformational changes. Classical VCF showed that rapid conformational changes associated with channel activation occur close to the extracellular ASIC pore entry but also at distant sites, such as the finger and acidic pocket ^19,45^, which fits our observation of an early contraction of AcP-AT and AcP-RT (t½ ∼ 0.8 μs) Classical VCF combined with the site-directed placement of quenching groups can indicate whether the distance between the fluorophore and the quenching position increases or decreases in a given functional transition ^46^. When this approach was applied to the acidic pocket of ASIC1a, it showed surprisingly more distance changes that were slow than conformational changes associated with channel opening ^19^, consistent with our observation that rapid distance changes in only two of three axes of the acidic pocket are linked to ASIC activation. The AcP-RT collapse may belong to a later step or depend on Ca^2+^ depletion. Probing distance changes relative to the β1-β2 linker of the palm showed besides other observations also an intersubunit approach at this level (Ala81, Gln84) occurring early in the activation pathway ^45^, reflecting the central vestibule contraction that we identify here as an early event.

Cahill et al. ^17^ suggest that the activation involves a change of TM2 from twisted to untwisted: their Ca^2+^-depleted and pH-opened structure has a linear TM2 and untwisted helices, leaves consequently no space for a pore-lining re-entrant loop, which is unresolved in all open structures. Our simulations started from the closed h6VTL model, and their conducting states keep the re-entrant loop in the lower pore. In cond A, the permeating Na^+^ was retained by His28, with Ser25 and Thr26 intermittently, for ∼ 100 ns until this area finally dilated, and the ion reached the intracellular side. The deepest dehydration occurred at the re-entrant loop and not at the gate. A possibility is that simulations and experimental open states represent successive states, with a loop-lined pore preceding TM2 linearization and displacement of the loop, or they may reflect different conditions. Microsecond simulations cannot test whether TM2 linearization follows on a longer time scale. The contribution of the re-entrant loop to the activation can be tested by substitutions of T26 or H28. Indeed, T26V already increases activity and reduces selectivity ^17^. Regarding the amplitude of the conformational changes, most of our results converge to the idea that the channel can permeate Na^+^ upon smaller changes than that observed in the toxin-opened or the Ca^2+^ and pH-opened structures. In our hands, at the time of permeation, the AcP and the central vestibule had covered 30-50% of the resting-to-toxin-opened difference, the pore Cα distance (∼ 11Å) was well below that of the experimental structures (∼ 14.4 – 20 Å).

The two conducting states differed by 5.4 Å Cα RMSD and lay 4.1 and 5.2 Å from the toxin-opened structure, and the pH-aware TMD toward 4NTW never approached either of them; the toxin-opened structure thus does not appear to lie on the proton-activation pathway. This agrees with the distinct signature of MitTx activation in voltage-clamp fluorometry and with MitTx opening of the channel ^17^. The pores, specifically, differed: at G437 the radius was 1.5–2.1 Å in cond A and cond B, against ∼2.7 Å in 4NTW and ∼5.0 Å in the calcium-depleted, pH-opened structure, and Na⁺ crossed with 4–5 water molecules at the GAS belt. Cahill et al. describe a transition from higher to lower selectivity within a single proton-activation event and suggest that the open structures OL and OM, which differ by only ∼1 Å Cα RMSD and have relatively unconstricted pores, correspond to the low-selectivity state. We suggest, without having tested it, that the narrow, loop-lined pores of cond A and cond B correspond to an earlier, more selective conducting state. Simulating Na⁺ and K⁺ permeation through cond A, cond B and 9E4E would test this. Controlled pH MD is a path-following approximation, not an equilibrium method: protonation states are held fixed between updates (every ∼0.5-2 µs at later times), they are assigned by comparing each PB pKa estimate with the imposed pH, and no convergence of the protonation pattern is sought. In the comparison with cpHMD, the two approaches agreed for many residues but not for others (|Δf(prot)| ≥ 0.3 in 22% of Asp and 53% of Glu residues at low pH; **Figure 2, S2**). Our trajectories are short compared with the millisecond time scale of ASIC activation, only two of six low-pH channels conducted, and the low-pH trajectories were longer than the high-pH controls (up to 16 versus 13 µs). One of the four controls ended at 7 µs. A transmembrane potential several times larger than physiological (−1.05 to −1.15 V in the single-bilayer and ∼800 mV in the double-bilayer systems) was applied; permeation occurred under both field types and the high-pH controls included both, but an influence of the field on the rate or extent of the conformational changes cannot be excluded. PMFs are occupancy profiles rather than equilibrium free energies. In one of the conductive channels, the wrist and pore re-contracted after 16 µs. Finally, a single starting structure (h6VTL) was used, so that pathways from other closed conformations were not explored.

Static structures provide the end points of activation but not the order in which a protein reaches them, and the available open structures differ from one another in the diameter of the pore and the TM2 arrangement ^14,17^. Our controlled pH MD simulations started from the resting state and were allowed to evolve until Na^+^ permeation was observed with no constraints other than the imposed pH. At low pH, the extracellular domain responded first (t½ ≤ 1.5 μs), involving the linker clasp (Glu79-Glu413), two of the three directions of the acidic pocket, the thumb-palm approach, and the central vestibule contraction. This was followed by the wrist expansion (t½ ∼ 6 μs) and pore dilation (≥ 9 μs), t½ indicating the separation of the low-pH from the high-pH ensemble. Each of the other two approaches covered a different part of this sequence. Obviously, given their length, the two ∼ 2 μs cpHMD trajectories could only confirm the early responses. In the cpHMD, Acp-AT was rapidly well separated (p = 0.026) and the central vestibule narrowed by 0.5 Å, whereas the wrist showed only a beginning of widening by 0.2 – 0.3 Å (**Figure 6**). The pH-aware TMD reports mechanical accessibility of conformational changes and is not designed to establish an order of sequence and indeed, we measure its progress in terms of reached imposed RMSD. Nevertheless, its results are compatible with the controlled pH MD: the pore followed the wrist in both replicates, with a half-rise of 2.3 and 2.0 Å of imposed RMSD for the wrist, 2.1 and 1.7 Å for the pore (**Figure 5G, H**). Unlike some local ECD responses, which were also observed in a small number of high-pH subunits, the regional areas, namely the vestibule, the wrist and the pore were never engaged at high pH (**Figure 3J**). The wrist expansion, which our study identifies as the mechanically costly step, may therefore be where the paths to activation and desensitization diverge. In our simulations, it was engaged in three out of six low-pH channels, and the two conducting structures (cond A and B) reached different wrist expansions (+2.4 and + 5.7 Å) for a similar pore expansion (+2.6 and +2.1 Å, **Figure 4**, Supplementary Table 1). These data predict that restraining the wrist should impair activation but spare the early AcP signals, occurring earlier.

## Methods

### System preparation and simulation protocol

In this study, human ASIC1a was modeled starting from the chicken ASIC1 resting-state structure (PDB: 6VTL) ^11^ and humanized with SWISSMODEL ^47^. The open-state reference structure used for the TMD target was PDB: 4NTW ^14^. The channel was embedded in a lipid bilayer with explicit water molecules, following the protocol previously described ^6^. Some boxes contained a POPC-only membrane, while a second group of simulations contained a mixture close to the known nervous cell membrane composition. The systems were paired, for example the ‘nervous-cell-like’ membranes are found in four boxes, two at high and two at low pH. The boxes are described in **Table 1**. Structures with corrected missing loops and human sequence are thereafter named h5WKU, h4NTW or h6VTL. All unrestrained simulations (controlled pH MD and cpHMD; **Table 1**) started from h6VTL, which contains the re-entrant loop. In 6VTL this loop was placed by rigid-body fitting of the loop of the desensitized structure (6VTK) into the resting-state map, whose density was not sufficient for unambiguous model building ^11^. The pH-aware TMD simulations started from h5WKU and were driven toward h4NTW; neither model contains the re-entrant loop.

Sodium and chloride ions were added to achieve physiological ionic strength (∼150 mM NaCl) and calcium ions were initially placed like before ^49^, two per acidic pocket and three in the central vestibule, at the approximate locations of divalent cations sites extracted from chicken X-ray structures ^12^.

Simulations were run with GROMACS 2018.6 ^50^, the CHARMM27 protein force field with CMAP corrections ^51,52^, the CHARMM36 lipid force field ^53^ and the TIP3P water model. The time step was 2 fs, with bonds to hydrogen atoms constrained by LINCS. Temperature was held at 310 K with the Nosé–Hoover thermostat (solute, membrane and solvent coupled separately, τ = 1 ps) and pressure at 1 bar with the Parrinello–Rahman barostat (semi-isotropic, τ = 5 ps, compressibility 4.5 × 10⁻⁵ bar⁻¹). Electrostatics were computed with the particle mesh Ewald method ^54^, with a real-space cutoff of 12 Å; van der Waals interactions were switched off between 10 and 12 Å. Coordinates were written every 100 ps.

Membrane potential. In the single-bilayer systems (‘spl’), a constant electric field of −0.05 V nm⁻¹ was applied along the membrane normal ^55,56^, corresponding to a transmembrane potential V = E·Lz of −1.05 to −1.15 V for box heights of 210–230 Å. In the double-bilayer systems (‘dbl’), Vm was set by the difference in ion number between the two aqueous compartments^48^ to approximately 800 mV (negative inside).

Between protonation update intervals, PDB snapshots were extracted from the running GROMACS trajectory and passed to the PBEQ module of CHARMM for Poisson–Boltzmann pKa calculation. Protonation states were updated, and after minimization and equilibration, the simulation was restarted with the new protonation assignment.

### Controlled pH MD pipeline

The pipeline is based on the ensemble pKa calculation approach introduced previously ^6^ but adapted here for use as an iterative pH monitoring during long MD simulations. At intervals of 100–2000 ns (median 500 ns; **Supplementary Table 3**), the simulation was paused and the protonation probabilities of all Asp, Glu, His and Lys residues were evaluated using the PBEQ module of CHARMM ^57^. The module was applied to solve the linearized Poisson–Boltzmann equation on a fine finite-difference grid to estimate the electrostatic free energy of protonation for each titratable site in its local structural and electrostatic environment. All Asp, Glu, His and Lys residues were subjected to pKa evaluation at each update. A residue was assigned its protonated form if its calculated pKa exceeded the target pH, and its deprotonated form otherwise. The full system was then submitted to a brief energy minimization and equilibration before the simulation was resumed. The target pH was set to 5.0/5.5 for activating conditions and 7.4/8.0 for non-activating conditions (**Table 1**).

### Explicit-ion inclusion

Structurally resolved ions were retained explicitly in the PB grid: Cl⁻ and Na⁺ within 3 Å, and Ca²⁺ within 6 Å, of the protein at the time of evaluation. This threshold selection follows our previous analysis ^6^, **Supplementary Fig. 9**, which showed that the pKa shift attributable to a monovalent ion drops below 0.1 units beyond approximately 3 Å.

#### Update intervals

Update intervals were not uniform. Early in the trajectory, when conformational changes are expected to be most rapid, intervals were as short as 100 ns; The intervals of every simulation are given in **Supplementary Table 3**.

#### Electrostatic relaxation

Following each protonation reassignment, the system was re-equilibrated through six successive short stages in which positional restraints on heavy atoms were progressively released (restraint force constants: 10, 5, 2, 1, and 0.5 kcal mol⁻¹ Å). This protocol was adapted from CHARMM-GUI membrane builder defaults and is expected to allow bond and angle geometries to relax before unrestrained dynamics resume. No LINCS or bond-constraint failures were encountered throughout the trajectories.

### Validation of the controlled pH MD pipeline

Several analyses address the risk that residues remain captured in their initial protonation state and that the trajectory is therefore dominated by hysteresis. Protonation was followed and adjusted in 27 Asp, 34 Glu, 11 His and 25 Lys residues per subunit. As a test of the principal protonation assignments, shorter cpHMD simulations using the Roux-laboratory algorithm ^32,33^ were carried out. Protonation was compared between the two methods during the first 1800 ns duration of the cpHMD simulations and the first 1800 ns of the controlled pH MD simulations. As illustrated by 1) plots of the time course of f(prot), 2) average f(prot) values over the interval 1000-1800 ns of specific titratable residues or 3) average f(prot) values for Asp, Glu, His and Lys residues, f(prot) was qualitatively similar in both approaches, with a tendency to slightly lower values in the cpHMD approach (Figures 2A-E, S1A and S1D-F). A structural projection of the f(prot) values highlights differences between surface-exposed residues and interior residues (Fig 2C). The frequency of f(prot) changes along the simulation was similar between the two approaches or higher with controlled pH MD as compared to cpHMD (Figure S1B). These results provide independent cross-validation that the key protonation events identified in the controlled pH MD trajectory reflect genuine pH-dependent physics rather than artifacts of the single-frame PB evaluation.

F(prot) was followed over the complete time course of controlled pH MD simulations, as illustrated for representative titratable residues of different domains (Figures 2F and S2A), demonstrating that f(prot) changes occur also late in the simulation. Although the frequency of f(prot) changes was highest in the first 3 μs of the simulations, a significant frequency persisted to the end of the simulations (Figure S2B), demonstrating the reversibility of protonation events. F(prot) averaged over all residues of an amino acid type, at low pH, shows first rapid, then slower increases in f(prot), that saturate at ∼ 0.35 (Asp), ∼0.4 (Glu), ∼0.8 (His) and ∼1 (Lys), while the f(prot) values at high pH at the end of the simulation were ≤ 0.1 for Asp, Glu and His, and ∼0.8 for Lys (Figure S2G-H).

### Targeted MD simulations (pH-aware TMD)

Two pH-aware TMD trajectories starting from the closed h5WKU model (no re-entrant loop) were generated using NAMD 2.13 (CUDA build)^58^ with a harmonic restraint on the backbone Cα RMSD relative to 4NTW. The full RMSD range (∼4.4 to ∼1.0 Å) was divided into eight equidistant rounds of approximately 0.43 Å each. Between rounds, the PBEQ-based protonation update was applied at the current structural state and the system was briefly re-equilibrated. The re-entrant loop was not present in the structure.

### Structural observables

Residues are numbered according to human ASIC1a (UniProt P78348). For four regional observables (vestibule, wrist, re-entrant loop, pore), the arithmetic mean of the Cα–Cα distances across the three C3-symmetry-related subunit pairs (AB, BC, CA) was computed, yielding one value per residue, then averaged over the residues of each region. Residues were retained within a region only if their inter-subunit Cα distance changed in a consistent direction between 5WKU and 4NTW (see **Table 2**). While the 6VTL model was used to build the initial coordinates, the distances, selected at the beginning of the project, were based on the 5WKU model. The linker clasp (Glu79–Glu413 Cα–Cα distance, between the end of β1, the extracellular continuation of TM1, and the β11–β12 linker) and the Asp357–Lys211′ distance (minimum distance between the Asp437 carboxylate oxygens and the Lys211′ Nζ) were computed per subunit, with the three subunits treated as independent replicates (n = 18 and 12). While the four regional observables can be viewed as contractions/expansions along a plane normal to the protein principal axis, each acidic pocket collapse can occur at different scales and speeds along different orthogonal dimensions. To describe accurately its response to the pH, three geometrically orthogonal descriptors were defined as inter-residue distances that decompose the pocket’s closing motion along spatial directions independent of the channel axis: the axial-tangential (AcP-AT), radial-tangential (AcP-RT) and axial-radial (AcP-AR) distances (**Figure 1**). The three subunits were treated as independent replicates (n = 18 low pH, n = 12 high pH), because these ensembles are spatially distant and carry independent protonation microstates. The residue pairs defining each observable and its distance in the resting (h5WKU, h6VTL) and toxin-opened (4NTW) structures are given in Table 2.

Timeseries are displayed as mean ± SE. Trajectories longer than 16 µs (low pH) or 13 µs (high pH) were truncated at these times for all analyses of the controlled pH MD simulations; shorter trajectories were used in full. PMFs were computed from the raw distance distributions (30 bins, 0.5–99.5 percentile range of pooled data), probability densities averaged over replicates, PMF = −RT ln P(x) at 310 K, shifted to minimum of zero; shaded bands are SD over 300 bootstrap re-samplings. PMFs were computed over all frames of each trajectory, on a grid shared by the two pH groups; bins visited by fewer than two trajectories were left undefined. Because the simulations are not at equilibrium (activation occurs in two of six trajectories), the PMFs describe the conformational occupancy sampled here rather than equilibrium free energies, and the position of a minimum is resolved to one bin (0.1–0.7 Å depending on the observable).

### Definition of the conducting reference and monitoring of activation progress

A Na^+^ permeation event was defined as the passage of a Na^+^ ion through the pore from the extracellular to the intracellular side, with the permeation time set at the moment the ion passes Gly437. Accessibility studies have placed the gate at Asp434-Gly437 ^39^. For the traces shown in Figure 4, ion positions (ions within 8 Å of the pore axis in the membrane plane) were followed along the membrane normal and compared with the z levels of the Cα atoms of Tyr71 (wrist), Gly437 (gate), Gly444 (GAS belt) and His28 (re-entrant loop). Structural observables were calculated at 0.1 μs spacing, and the permeation frame is the frame closest to the permeation time.

Taking advantage of the fact that our simulations underwent the full transition from the closed state to activation, evidenced here by Na^+^ permeations, the progress toward activation was referenced to the simulations themselves. In addition, the available open structures were obtained either with a toxin bound ^14^ or in calcium-depleting phosphate buffer (see introduction), functional evidence points to more than one open state ^1^. The re-entrant loop is not resolved in any open-state structure, preventing any guess about the geometry a spontaneously conducting channel should be expected to adopt. For each observable and each trajectory, a pre-activation baseline was computed as the mean over 0.5-1.0 µs, in order to exclude any possible initial relaxation. This window was chosen to lie within the duration of the shorter cpHMD trajectories, so that the same definition could be applied to both sets of simulations (see cpHMD section). For each of the Na^+^ conducting trajectories, the displacement at conduction was computed as the mean of the observable at the permeation frame minus that trajectory’s baseline; the mean of these two values defined the conducting displacement, the reference in Ångström against which all replicates were compared. For every replicate we then computed the reached state, the mean of the observable over the last 3 µs of that trajectory, and the activation fraction, defined as (reached − baseline) divided by the conducting displacement. This fraction is signed toward the conducting geometry, so that motion away from it, or orthogonal to it, does not contribute. A replicate was counted as engaged for a given observable when its activation fraction reached 0.67. The same threshold was applied identically to all observables.

The last 3 µs of each trajectory was used because in such a stochastic process transitions are never expected to occur at the same times in different trajectories; the window therefore captures each replicate’s reached state irrespective of when it was attained.

### Timing of the responses

To compare the timing of the responses in the controlled pH MD simulations, the average time course of each observable at low pH was compared with that at high pH (running median over 0.4 µs). The final separation was the difference between the means over the last 3 µs of each group, and t½ was the first time at which the separation reached half of its final value and remained at or above it for at least 1 µs. t½ is an ensemble-level measure derived from the average time courses, which was defined only for observables with a significant pH response.

### RMSD and RMSF

RMSD (Cα atoms) from the first frame (t0) of each trajectory, i.e., the equilibrated h6VTL starting model, was averaged over the last 3 µs of each trajectory. Per-residue RMSF was calculated over the full trajectories and was then averaged over the residues of each segment (protein 26–453, re-entrant loop 16–36, thumb 305–356, knuckle 383–404)

### Statistics

Group comparisons were made on one value per independent replicate, the reached state defined above, using the two-sided Mann–Whitney U test, chosen over the t-test given the sample sizes and the absence of a normality assumption. The replicate unit is the channel for the inter-subunit regional observables and the RMSD (n = 6 low pH, 4 high pH) and the subunit for the per-subunit observables and the RMSF (n = 18 low pH, 12 high pH). Per-frame values were never used as independent observations. Because the three C3-related edges of a regional observable are not independent, regional observables are never counted per subunit. Note that these structural observables were defined from the 5WKU and 4NTW structures before the simulations were analyzed and each tests its own prediction; for this reason, P values are not corrected for multiple comparisons.

### Analysis of the conducting structures

The conducting structures were taken at the permeation frames. Their per-residue Cα deviation was calculated for the subunit pairs A/D, B/E and C/F. To scale the Cα RMSD between them, we calculated the within-basin RMSD of each conducting trajectory, i.e., the Cα RMSD to its permeation frame over that frame and the five frames on either side (±0.5 µs, 0.1 µs spacing), and the baseline of the measurement, the Cα RMSD between the initial coordinates of independently set up resting systems (five systems, 10 pairs).

Pore-radius profiles were calculated with HOLE ^59^ through the mdahole2 interface of MDAnalysis ^60,61^ using protein atoms, a sampling step of 0.22 Å, an end radius of 20 Å, and the search seeded at a point on the pore axis at the gate (Gly437 level). Profiles were computed for the resting (h6VTL), toxin-opened (h4NTW) and Ca²⁺-depletion/pH-opened (9E4E; ^17^) structures and for cond A (13.0 and 13.1 µs) and cond B (11.0 µs). The radius profiles of all but 9E4E are plotted against the pore axis with the Cα levels of Gly437 and His28 marked (Fig. 4C); for 9E4E, only the pore surface is shown (Fig. 4D), and its radius at the gate is given in the text. For the permeating Na⁺ of each conducting trajectory, the first coordination shell was defined as the O and N atoms within 3.2 Å and assigned to water, protein, lipid or ion.

### Analysis software

All analyses were performed using Python 3 with NumPy, pandas, SciPy, and matplotlib. ChimeraX (version 1.9rc202411272016) and VMD (1.9.4a57) were used for structural analysis and visualization.

## Data availability

The data that support the findings of this study are available from the corresponding author upon request.

## Code availability

Simulation input files and analysis scripts are available from the corresponding author upon request.

## Author contributions

O.B. and S. K. conceived the study. O. B. and S. K. wrote the manuscript. All authors approved the final version of the manuscript.

## Supplementary information

**Supplementary Figure 1.**
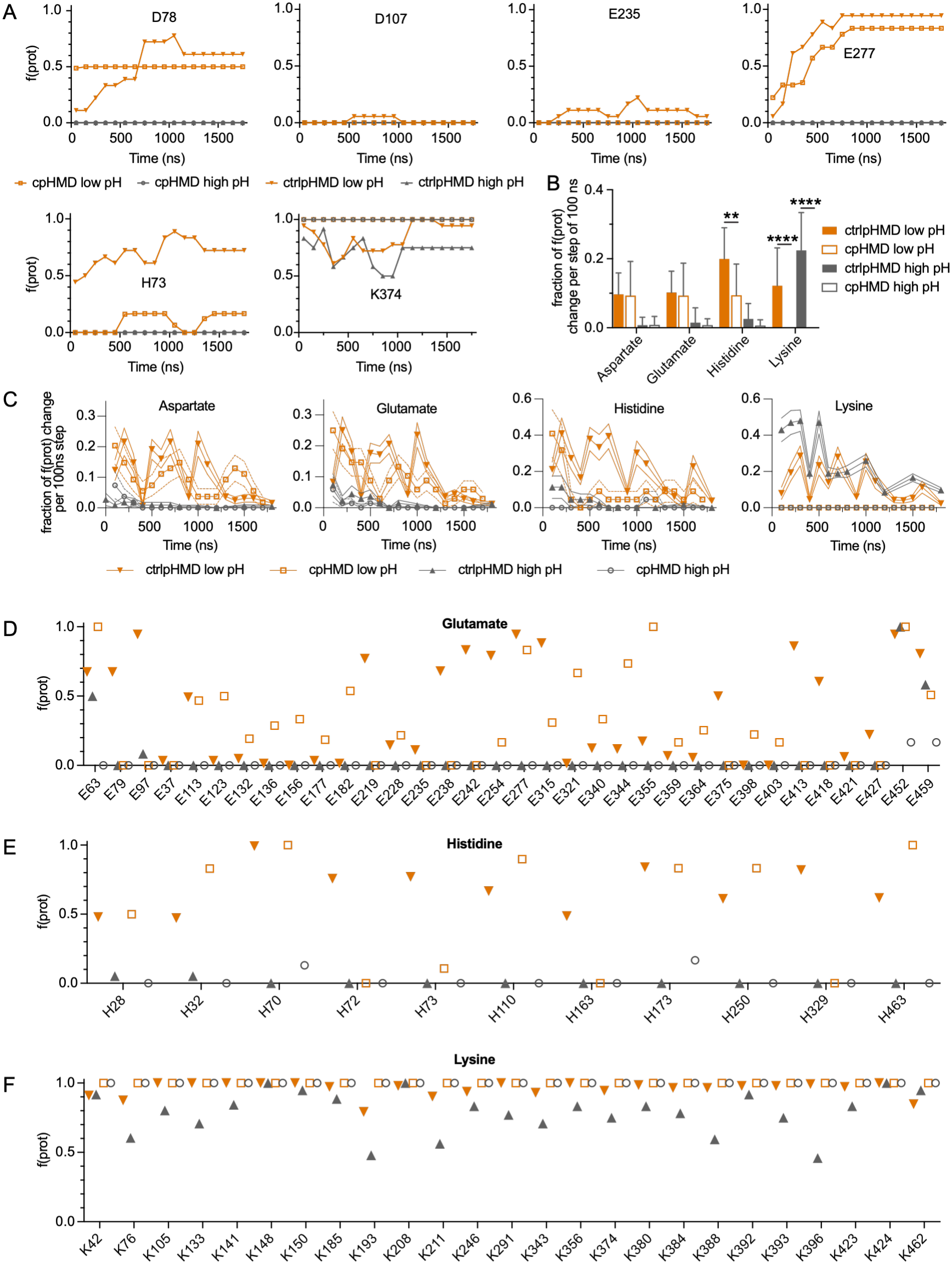
Comparison between ctrlpHMD and cpHMD of protonation changes along the MD simulations. **A**) Time course of the fraction of protonation (f(prot)) determined during the first 1800 ns of controlled pH MD (ctrlpHMD) and cpHMD simulation at low and high pH conditions for selected residues. The data are averaged from the three equivalent residues per channel (1 per subunit) and the number of independent simulations per condition, which was n=6 for ctrlpHMD at low pH, n=4 for ctrlpHMD at high pH, and n=2 for cpHMD at each pH condition. In A, no measure of variability is shown. **B**) Fraction of changes in f(prot) per 100ns for the four titratable residue types and the four conditions, as indicated, during the first 1800 ns of the simulations. For each residue and time point, it was determined whether its f(prot) changed in a given simulation. If it changed in all trajectories at this time point, the value was =1. Data are averaged over all residues over a given amino acid type. Plotted as mean ± SD (n=11-34). Statistical comparison between MD type was done by two-way ANOVA and Tukey post-test, indicated for comparison at same pH conditions as **, p<0.01 and ****, p>0.0001. **C**), Time course of the fraction of changes in f(prot) per 100ns step, determined as indicated under **B**, for the initial 1800 ns of simulation. **D-F**) F(prot) is plotted for the two simulation types and 2 pH conditions of the period 1000-1800 ns, for **D**) Glutamate, **E**) Histidine and **F**) Lysine residues. Differences between the two simulation types: Δf(prot) ≥ 0.3 in 22% (low pH) and 7% (high pH) of the Asp residues (Figure 2B in the main text; Asp78 and Asp313 were similar or identical), in 53% and 9% of the Glu residues (D) and, for Lys at high pH, in 28% of the residues (F; at low pH, Lys was very similar at all positions). At low pH, most His residues had f(prot) ≥ 0.5 in ctrlpHMD, but only about two thirds in cpHMD; at high pH, the two were very close (E). At high pH, f(prot) of Asp, Glu and His was generally close to 0. In cpHMD, f(prot) of Lys was 1 for all residues, whereas ctrlpHMD showed many fluctuations of Lys f(prot) at both pH, with higher values at low pH (A). In the averages per residue type (Figure 2D in the main text), His at low pH took longer to reach a steady state in ctrlpHMD, and Lys at high pH had f(prot) = 1 in cpHMD and ∼0.8 in ctrlpHMD.

**Supplementary Figure 2.**
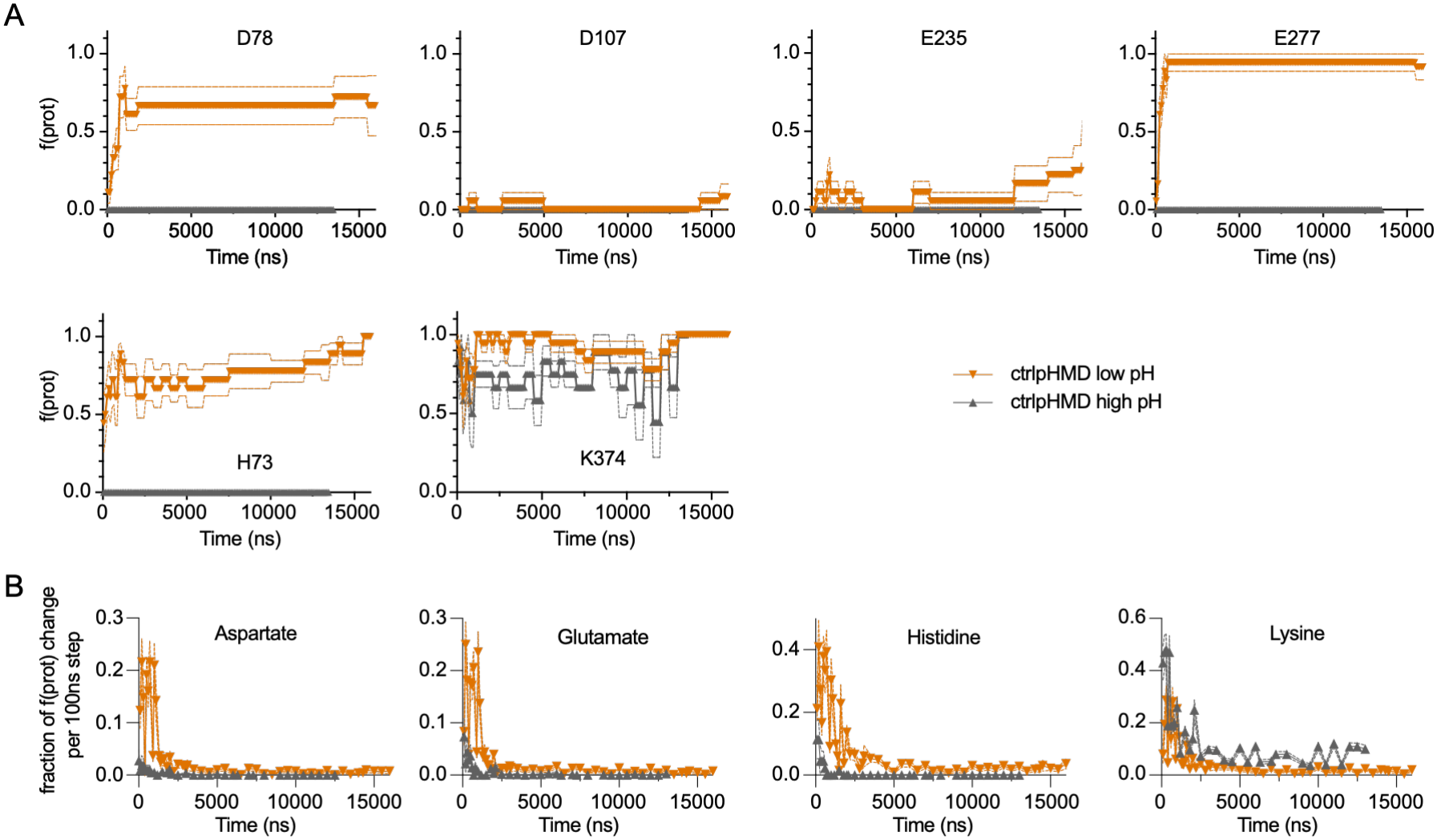
Evolution of fraction of protonation in controlled pH MD simulations. Data are from ctrlpHMD simulations of t=0-13’000 ns for high pH, 0-16’000 ns for low pH. **A**) Time course of f(prot) of selected residues during the ctrlpHMD simulations (average ± SEM, n=6 for ctrlpHMD at low pH, n=4 for ctrlpHMD at high pH). **B**) Fraction of changes in f(prot) by 100-ns step, determined as above. For each titratable residue, f(prot) was compared every 100 ns with the previous f(prot). If f(prot) changed, “1” was attributed, if f(prot) did not change, “0” to quantify the frequency of f(prot) change. Since the f(prot) changes were determined at later time points only every few hundreds of ns, each calculated value was divided by the multiple of 100ns (i.e. if the fraction of f(prot) change was 0.5, but it was only changed after 500ns, the corrected f(prot) change was 0.1). For a given residue, the average of f(prot) changes from the identical residues per channel trimer and of the number of simulations (n=4-6) was calculated at each time point. The figures show the average change in f(prot) for Asp, Glu, His and Lys residues over time.

**Supplementary Fig. 3.**
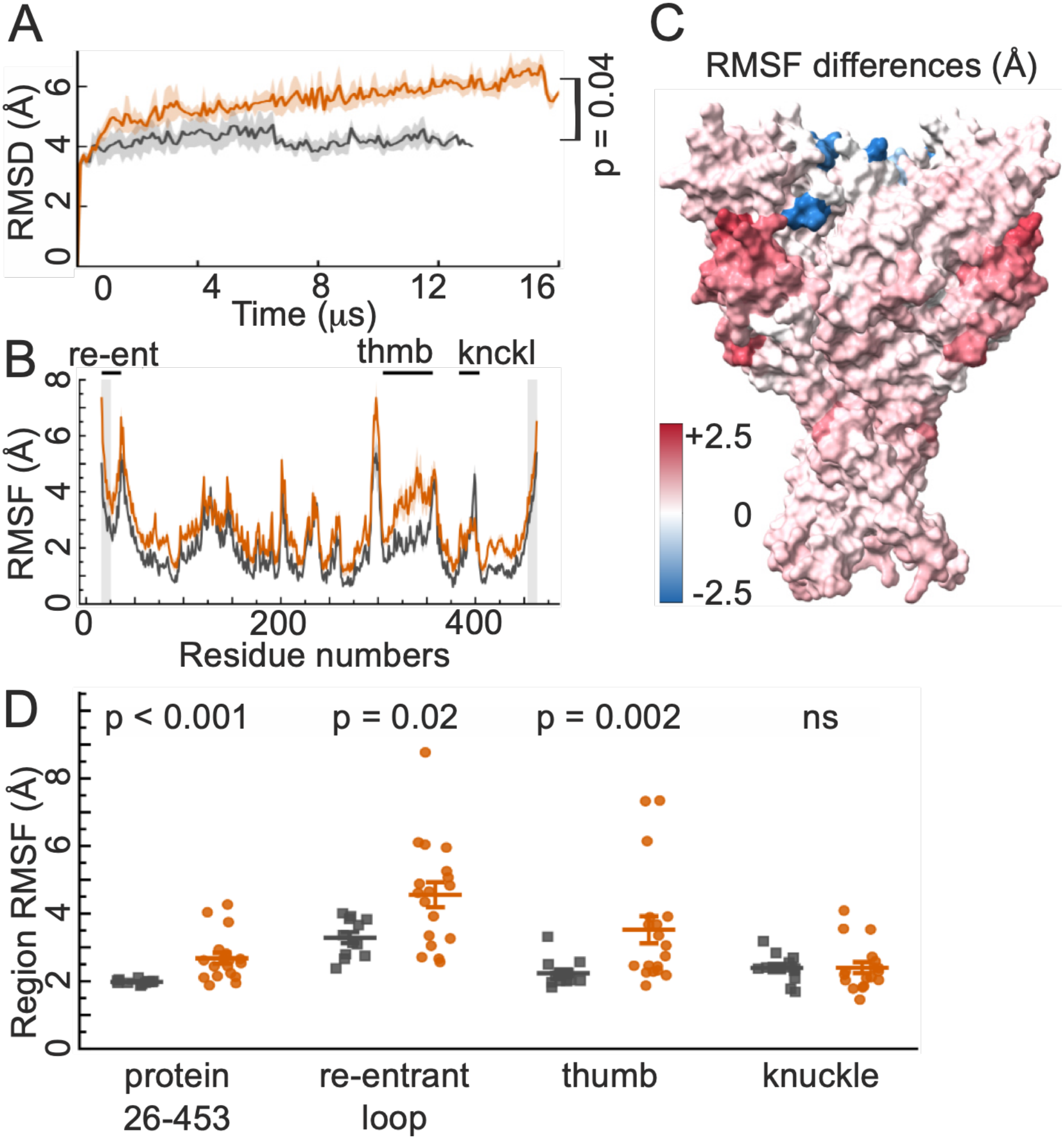
Global dynamics at low and high pH. **A)** Cα RMSD relative to the resting structure (h6VTL) over time for the low-pH (orange) and high-pH (grey) ensembles (mean ± SE across the trajectories available at each time; n = 6 low pH, n = 4 high pH at the start, decreasing as the shorter trajectories end; trajectory lengths in Table 1 of the main text). The bracket compares the per-trajectory means over the last 3 µs (one value per channel; p, two-sided Mann–Whitney U test). **B)** per-residue Cα RMSF over the full trajectories (mean ± SE across subunits; n = 18 low pH, n = 12 high pH); bars mark the re-entrant loop (re-ent, residues 16–36), the thumb (thmb, 305–356) and the knuckle (knckl, 383–404); grey bands, residues 16–25 and 454–463, excluded from the protein mean (bottom), not from the segment means. **C)** per-residue difference of the mean RMSF (low minus high pH) mapped onto the molecular surface of the resting state (5WKU); red, higher fluctuation at low pH; blue, lower. **D)** RMSF averaged over the protein (residues 26–453) and over the three segments marked above, one point per subunit (n = 18 low pH, n = 12 high pH; bars, mean ± SE; p, two-sided Mann–Whitney U test; ns, not significant).

**Supplementary Fig. 4.**
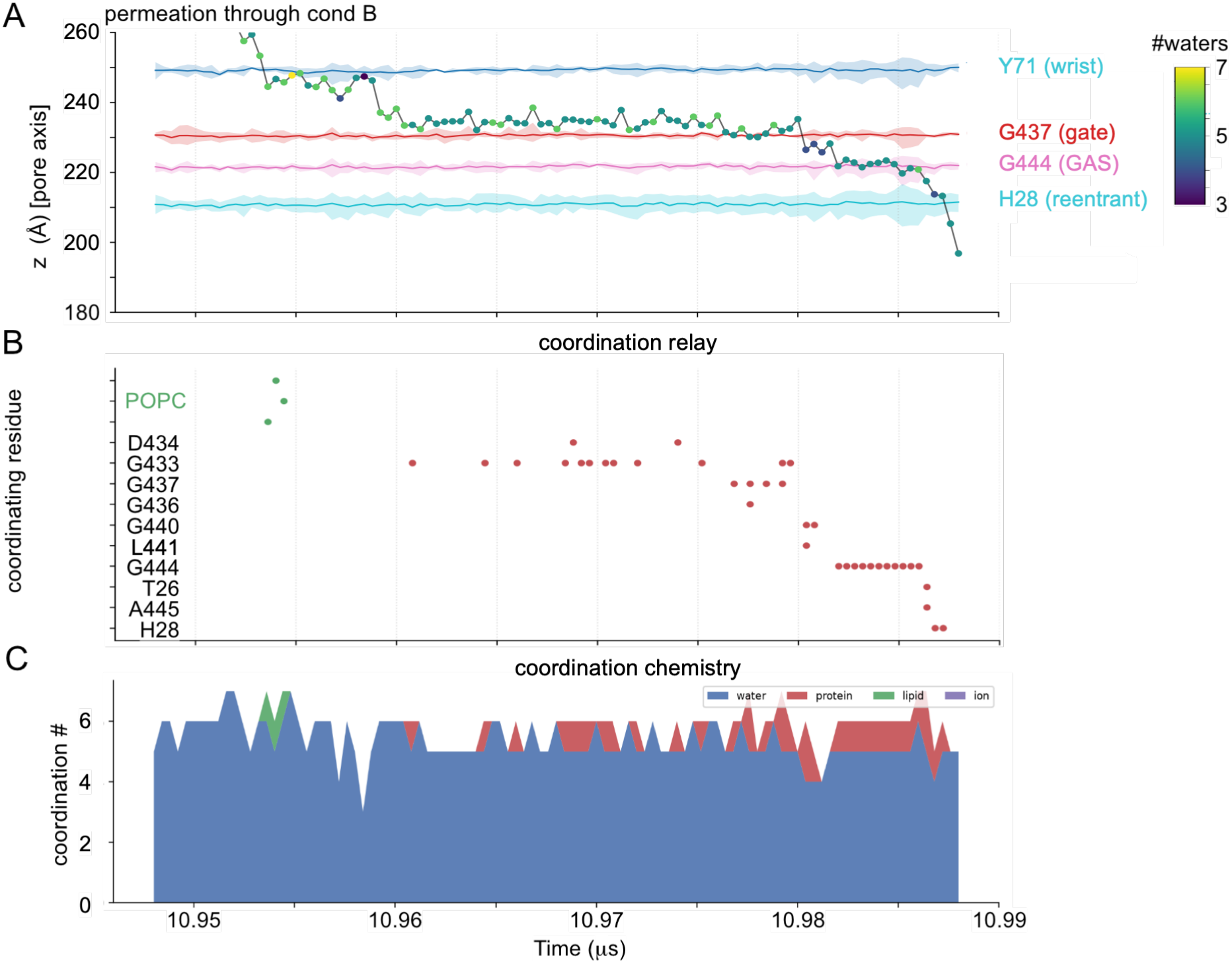
Na^+^ permeation through cond B. **A)** Axial position (z) of the permeating Na⁺ in cond B (dbl_2_5.5_def, permeation at 10.98 μs) versus time, coloured by the number of first-shell water molecules. Horizontal bands give the z-levels (mean ± subunit spread) of the wrist (Y71), gate (G437), GAS belt (G444) and re-entrant (His28) rings. **B)** Coordination relay: lipid or protein residues within 3.2 Å of the Na⁺ at each frame, showing that in this conductive state and this fast permeation the longest interactions take place at the levels of the gate and the GAS belt. **C)** First-shell coordination of the Na⁺ versus time, partitioned into water, protein, lipid and ion contributions.

## Supplementary Tables

**Supplementary Table 1.** Displacement of the observables in the two conducting channels at permeation. Distances in Å (the observables are defined in Table 2 of the main text). Baseline, mean over 0.5–1.0 µs of each trajectory; at permeation, value at the frame closest to the permeation time (cond A, Traj_5.0.1, 12.97 µs; cond B, dbl_2_5.5_def, 10.98 µs); Δ, at permeation minus baseline. Mean Δ, the average of the two trajectories, is the conducting displacement used as the reference of the success ladder (Fig. 3J); the success threshold is 0.67 × mean Δ. Last column: mean Δ as a percentage of the 4NTW−6VTL difference in Table 2 of the main text.

| **Observable** | **cond A: baseline → permeation (Δ)** | **cond B: baseline → permeation (Δ)** | **Mean Δ** | **0.67 × mean Δ** | **Mean Δ / (4NTW − 6VTL), %** |
|---|---|---|---|---|---|
| Asp357–Lys211′ | 12.72 → 14.07 (+1.35) | 12.31 → 9.06 (−3.25) | −0.95 | −0.64 | 9 |
| Glu79–Glu413 | 14.04 → 15.06 (+1.02) | 14.71 → 14.87 (+0.16) | +0.59 | +0.39 | 59 |
| AcP-AT | 15.49 → 13.89 (−1.60) | 15.54 → 14.51 (−1.03) | −1.31 | −0.88 | 38 |
| AcP-RT | 17.38 → 16.57 (−0.81) | 17.81 → 16.91 (−0.91) | −0.86 | −0.58 | 51 |
| AcP-AR | 16.52 → 16.37 (−0.15) | 16.26 → 15.10 (−1.16) | −0.66 | — | 19 |
| Central vestibule | 23.05 → 22.40 (−0.66) | 22.47 → 20.78 (−1.69) | −1.17 | −0.79 | 29 |
| Wrist | 11.23 → 13.65 (+2.42) | 12.90 → 18.58 (+5.68) | +4.05 | +2.71 | 63 |
| Re-entrant loop | 13.35 → 12.21 (−1.13) | 13.66 → 16.39 (+2.73) | +0.80 | +0.53 | — |
| Pore | 8.76 → 11.37 (+2.61) | 8.80 → 10.89 (+2.08) | +2.35 | +1.57 | 41 |

—, no reference: AcP-AR did not separate between the pH groups and is not part of Fig. 3J, and the re-entrant loop is unresolved in the 5WKU and 4NTW structures, so Table 1 of the main text gives no difference to refer to. Note that the two channels moved in opposite directions for Asp357–Lys211′ (+1.35 and −3.25 Å) and for the re-entrant loop (−1.13 and +2.73 Å), so the 0.67 criterion has no clear meaning for these two observables. Asp357–Lys211′, Glu79–Glu413 and the three AcP distances are means over the three subunits of a channel; central vestibule, wrist, re-entrant loop and pore are mean inter-subunit Cα–Cα distances over the three subunit pairs, as in Table 2 (main text).

**Supplementary Table 2.** Timing of the responses (t½) with 95% confidence intervals. We define t½ as the first time at which the difference between the mean low-pH and high-pH time courses, each smoothed with a running median over 4 frames (0.4 µs), reaches half of its final value (last 3 µs of the trajectories, truncated at max 16 resp. 13 µs) and stays there for at least 1 µs. Confidence intervals are 95% percentile intervals from 10,000 cluster-bootstrap resamples in which whole channels were drawn with replacement within each pH group; notice that drawing subunits one by one gave narrower intervals, for example Glu79–Glu413 returned 0.1–1.9 instead of 0.1–3.6 µs. The mean courses, the final separation and t½ were recomputed in every resample (seed 20261211; a second seed agreed within 0.1 µs). Resamples in which t½ was undefined or the final separation changed sign were excluded. Final separation, low minus high pH as a percentage of the 4NTW−6VTL difference in Table 2 of the main text (negative, opposite to the toxin-opened direction).

| **Observable** | **n, low / high pH (channels or subunits)** | **Final separation (% of 4NTW−6VTL)** | **t½ (µs)** | **95% CI (µs)** |
|---|---|---|---|---|
| Asp357–Lys211′ | 18 / 12 | +31 | 1.3 | 0.0–6.3 |
| Glu79–Glu413 | 18 / 12 | n.a. | 0.3 | 0.1–3.6 |
| AcP-AT | 18 / 12 | +68 | 0.8 | 0.1–2.6 |
| AcP-RT | 18 / 12 | +100 | 0.8 | 0.4–3.2 |
| AcP-AR | 18 / 12 | −16 | n.d. | — |
| Central vestibule | 6 / 4 | +21 | 1.5 | 0.0–5.4 |
| Wrist | 6 / 4 | +44 | 6.0 | 0.7–11.2<sup>a</sup> |
| Re-entrant loop | — | — | n.d. | — |
| Pore | 2 / 4 | +60 | 8.8<sup>b</sup> | —<sup>b</sup> |

n.d., not defined: the pH ensembles did not separate (e.g., in AcP-AR: final separation of opposite sign). n.a., not applicable (Supplementary Table 1).
<sup>a</sup>, t½ was undefined or the final separation had the opposite sign in 1.6% of the resamples (central vestibule <0.1%); the interval rests on the others.
<sup>b</sup>, two low-pH channels only (the conducting ones), so no interval can be estimated; single-channel t½ against the high-pH mean: 9.0 µs (cond A) and 10.1 µs (cond B).

**Supplementary Table 3.** Protonation update intervals of the controlled pH MD simulations. Each cycle started with a Poisson-Boltzmann pKa calculation, in which ions sitting within 3 (monovalent ions) or 6 (divalents) Å of the protein were explicitly instructed, as well as the membrane width and position. It was followed by a protonation update, a trajectory production (following equilibration as explained in the methods), and the next update. Its duration was then the update interval. In the table below, trajectories are described as: n, number of cycles and interval: median (range) in ns. Shading highlights the median interval (≤ 200: no shading, 201-500: light blue, > 500: dark blue). The two channels of a double-bilayer system (abc, def) shared one schedule. Length: end of the last cycle. The analyses used up to 16 µs (low pH) and 13 µs (high pH), and only cycles starting within these limits are counted.

| **Simulation** | **pH** | **Length (µs)** | **Cycles (n)** | **0–2 µs** |  | **2–6 µs** |  | **>6 µs** |  |
|  |  |  |  | **n** | **interval (ns)** | **n** | **interval (ns)** | **n** | **interval (ns)** |
|---|---|---|---|---|---|---|---|---|---|
| **Low pH (5.0, 5.5), analysed up to 16 µs** |  |  |  |  |  |  |  |  |  |
| dbl210101 (abc, def) | 5.0 | 17.4 | 43 | 15 | 100 (100–200) | 8 | 500 (200–1000) | 20 | 500 |
| dbl_2_5.5 (abc, def) | 5.5 | 15.5 | 32 | 15 | 100 (100–200) | 10 | 450 (200–500) | 7 | 1200 (1000–2000) |
| Traj_5.0.1 | 5.0 | 19.0 | 24 | 8 | 200 (100–500) | 8 | 500 | 8 | 1000 (1000–2000) |
| Traj_5.0.5 | 5.0 | 17.5 | 25 | 8 | 200 (100–500) | 8 | 500 | 9 | 1000 (1000–2000) |
| **High pH (7.4, 8.0), analysed up to 13 µs** |  |  |  |  |  |  |  |  |  |
| dbl_2_7.4 (abc, def) | 7.4 | 13.5 | 28 | 12 | 150 (100–300) | 8 | 500 (400–500) | 8 | 1000 (500–1000) |
| Traj_8.0.1 | 8.0 | 13.0 | 26 | 8 | 200 (100–500) | 6 | 500 (500–1000) | 12 | 500 (300–1000) |
| Traj_8.0.5 | 8.0 | 7.0 | 13 | 8 | 200 (100–500) | 4 | 1000 | 1 | 1000 |
| **All simulations** |  |  | **191** | 74 | 100 (100–500) | 52 | 500 (200–1000) | 65 | 1000 (300–2000) |

